# Does integrating multiple sources of information correct detrimental host behavioral responses to perceived disease risk?

**DOI:** 10.64898/2026.12.16.774639

**Authors:** Dale T. Clement, Robert D. Holt, Nick W. Ruktanonchai, Omar Saucedo, Nicholas A. Kortessis

## Abstract

Human behavioral responses to disease risk are crucial to driving disease dynamics. To assess risk, hosts must integrate diverse informational cues. Many models assume hosts have reliable information about risk, yet hosts typically have access to informational cues that only indirectly correlate with true disease risk. These cues are typically contextual, with accuracy depending on myriad factors associated with the transmission landscape. It is yet unclear how host use of contextually accurate information affects disease dynamics. Our prior work shows that when hosts utilize a single piece of contextually inappropriate information, risk-averse behaviors can nonetheless increase transmission risk. In this study, we extend this work by asking whether an additional source of contextually-informative risk cues can offset uninformative cues. We considered three risk proxies: fixed place-based information, local host density, and local prevalence. We found that the effect of transmission mode on disease prevalence can be understood through the relationship between how hosts should respond to risk (the “optimal” response), how they actually respond given each information source, and what they would do if they didn’t respond. Moreover, each piece of information has a predictable effect on behavior that remains predictable even when an individual integrates multiple pieces of information — with an important asymmetry: adding equivalent density-based information is always capable of “breaking” a beneficial place-based response or “fixing” a detrimental one, while the reverse is not true. Access to accurate information, therefore, does not guarantee beneficial behavior, reflecting the importance of host information processing for behavior-transmission feedbacks.

## Introduction

Host movement plays a critical role in disease transmission, structuring infectious contacts between individuals and underpinning the spatial spread and persistence of the disease (Acevedo et al. 2015; Daversa et al. 2017; Stoddard et al. 2009). However, the landscape over which hosts move is not a neutral substrate: some locations are more desirable to hosts than others; some parts of the landscape facilitate movement while some parts inhibit it; and local conditions (e.g., presence of vectors, density of hosts, and pathogen suitability) may enhance or inhibit disease transmission (reviewed in Arthur et al. 2017; Manlove et al. 2022; Parratt et al. 2016). When hosts assess their chances of infection as they move, spatial variation in disease risk can lead hosts to alter their movement, which then feeds back to affect the spatial dynamics of infection (Ezenwa et al. 2016; Hawley et al. 2021; Hoverman and Searle 2016; LeJeune et al. 2026; Reitenbach et al. 2025; White et al. 2018).

Key determinants of this feedback are features of the environment that contain information related to infection risk, host processing of that information, and the dynamical consequences of host decision-making at the population level. Whether hosts can accurately assess and respond to infection risk is a question of what the types of information are available, with what reliability, and at what scale. Hosts are known to integrate a wide variety of informational cues when assessing infection risk. Non-human animals may rely on visual and chemosensory cues associated with parasites, pathogens, infected conspecifics, conspecific corpses, and excretions (e.g., feces; reviewed in Gibson and Amoroso 2022; Stockmaier et al. 2021). Humans utilize similar sets of sensory cues (Schaller and Park 2011; Van Leeuwen et al. 2023), but also use information derived from local social interactions (Funk et al. 2009; Wang et al. 2015), official disease case data (Ahituv et al. 1996; Philipson 1996; Yan et al. 2021), and public health guidance (Bedson et al. 2021; Wei and Ren 2026; Zewdie et al. 2022).

A better understanding of the effect of information scale, availability, and accuracy on host behavioral responses to disease risk is a “frontier” of behavioral-epidemiological modeling (Harris et al. 2026). Epidemiological models that study human behavioral responses to disease risk have primarily focused on sources of information that allow hosts to have direct and generally reliable access to transmission risk. For example, many models assume hosts have access to the number of cases, the number of deaths, or disease prevalence (reviewed in Bedson et al. 2021; Funk et al. 2010; Reitenbach et al. 2025; Verelst et al. 2016; Weston et al. 2018) and some models may include known biases such as reporting delays (Agaba et al. 2017; Cheng and Wu 2025; LeJeune et al. 2025; Weitz et al. 2020) or restricted information gathering (e.g., Banerjee et al. 2024; Harris et al. 2023; Morsky 2025; Perra et al. 2011). In many cases, though, information about transmission risk, even if available, may not be so reliable. For example, information may only be available on a coarser spatial scale than that of fine-scale contacts (Chang et al. 2021; Koher et al. 2023; Romeo-Aznar et al. 2022; Stoddard et al. 2013; Wilber et al. 2022); hosts may be inhibited from seeking out relevant information by mistrust or low engagement (Mao et al. 2024; Wei and Ren 2026); or transmission may depend on information that hosts do not have access to at all — such as carrier infectiousness or pathogen persistence in the environment (McCallum et al. 2017; Wilber et al. 2022). As a result, hosts must often rely on risk cues that allow only indirect access to true infection risk.

Host reliance on imperfect information is particularly important because the spatial distribution of infection risk varies across diseases and environments depending on the mode of transmission. Risk from an environmentally transmitted disease may depend primarily on whether conditions (e.g., water temperature; McCreesh and Booth 2014; Sauer et al. 2020) are conducive to pathogen growth and reproduction. Similarly the risk of vector-borne disease is often driven by spatial variation in the habitat, behavior, and community composition of vector species (e.g., Farajollahi et al. 2011). Even respiratory diseases, for which transmission depends heavily on host density, may have different risk maps if they are transmitted via fomites vs aerosols, as these modes of transmission require different mitigation measures (Leung 2021). Thus, to accurately assess and respond to infection risk, hosts must not only integrate disparate pieces of imperfect information, they must also correctly identify which pieces of information are most reliable in the context of a given pathogen. Failure to do so may lead hosts to behave in ways that are detrimental — increasing rather than decreasing exposure to disease risk (Clement et al. In Press).

In this study, we build on our prior work (Clement et al. In Press) demonstrating that when hosts act on unreliable information they can increase disease transmission and prevalence. Previously, we looked at proxies for risk that incorporated single informational cues (“place” or transmission coefficient *β*, local host density *N* , or local host prevalence *I/N*) across discrete modes of disease transmission (frequency-dependent transmission vs density-dependent transmission). We found an interaction between information type and mode of transmission, such that the informational cues that lead to detrimental host behavior depend heavily on the mode of disease transmission (Clement et al. In Press). Specifically, exclusive use of place information could be detrimental for diseases with density-dependent transmission, whereas exclusive use of density information could be detrimental for diseases with frequency-dependent transmission. However, our use of single information cues and discrete transmission modes prevented us from determining how commonly detrimental behavior occurs in the more complex information environments characteristic of pandemic settings and across diseases with a wider spectrum of transmission patterns.

Here, we extend this prior work by answering two primary questions: First, how much (or little) density-dependence in transmission is required for informational cues to switch from beneficial to detrimental, and is this consistent across information types? Second, how does integrating multiple sources of information affect the efficacy of risk-averse host travel behavior: Can utilizing additional information “fix” detrimental behavior, and can it “break” beneficial behavior?

Following Clement et al. (In Press), we use a “Simple Trip” movement model where individuals have a fixed “home” location and move by taking “simple trips” from their home to either a high transmission coefficient or a low transmission coefficient “away location” before returning home. Individuals respond to disease risk by spending less time in the away location perceived as riskier and spending more time in the away location perceived as less risky. Within each location, disease dynamics follow a susceptible-infected-susceptible (SIS) model. The present study extends Clement et al. (In Press) in two ways: First, we look at a gradient of transmission density-dependence ranging from purely frequency-dependent transmission (no density-dependence) to purely density-dependent transmission (linear density-dependence). Second, we allow hosts to perceive risk using any weighted combination of two distinct information cues.

## Methods

### Disease-free movement

Consider a large population of *N* hosts whose movement consists of day-to-day travel between their homes and local points of interest like work places, shops, parks, health care facilities, and other locations. Assume for simplicity that hosts divide their time between a home location — representing the state of being in one’s domicile rather than a broader physical location like one’s entire home city — and two away locations that differ in the degree to which they facilitate the spread of disease (i.e., one with a high transmission coefficient *β*_*H*_ and one with a low transmission coefficient *β*_*L*_; Figure 1a). This difference in *β* could be due to any intrinsic feature that affects disease transmission, such as differences in ventilation or hygiene policy for respiratory diseases, or differences in vector abundance for vector-borne diseases. Because individuals in the home location reside in their own domicile, contact is limited to other hosts within the same domicile and so contact with all hosts in the “home” location occurs at a much lower rate than in locations away from home where there are typically more individuals to be encountered (e.g., sports stadiums). Therefore, we assume the transmission coefficient at home, *β*_*home*_, is negligible (note that low levels of transmission at home have only a minor effect on equilibrium prevalence for the type of risk response considered in the present study — see supplement 5 of Clement et al. In Press).

**Figure 1:**
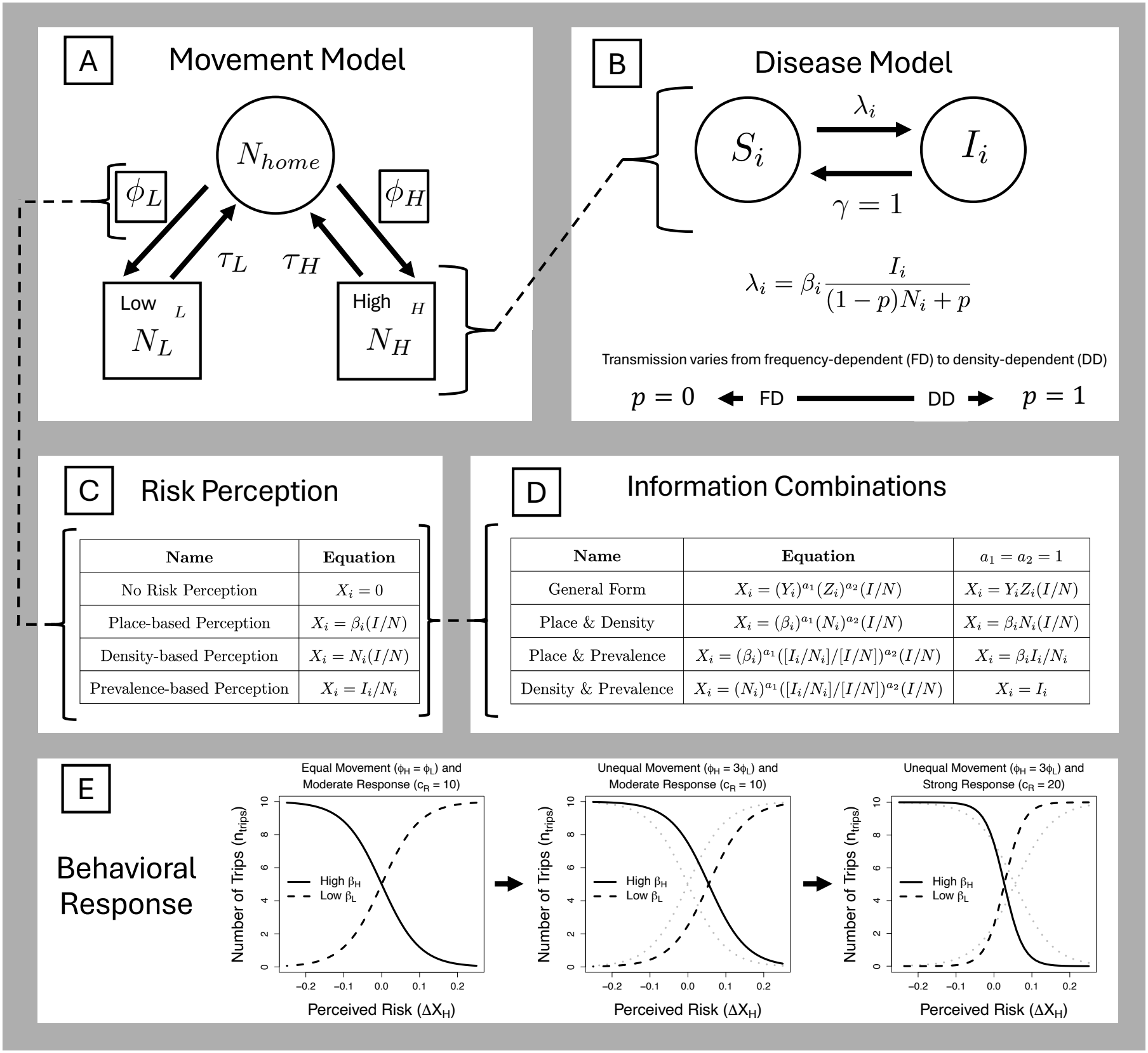
A schematic of the model structure. A) Movement follows a Simple Trip model with one home location, in which disease transmission is absent, and two away locations. One away location is assumed to have high transmission coefficient *β*_*H*_ and the other is assumed to have low transmission coefficient *β*_*L*_. B) Within each location, disease dynamics follow a Susceptible-Infectious-Susceptible (SIS) model. Transmission occurs with force of infection *λ*, which can span a gradient— governed by the variable *p*— from purely frequency-dependent (*p* = 0) to purely density-dependent (*p* = 1). C) Individuals use a combination of three pieces of information to assess disease risk in each away location: local transmission coefficient (i.e., “place-based” perception), local density (i.e., “density-based” perception), and local prevalence (i.e., “prevalence-based” perception). D) Combinations of information are given by a weighted log-scale sum of individuals pieces of information with weights *a*_1_ and *a*_2_. When the weights are equal to 1 (*a*_1_ = *a*_2_ = 1), the information combinations have natural biological interpretations. E) Changes in host movement is determined by the difference in perceived risk between the two away locations, Δ*X* = (*X*_*H*_ − *X*_*L*_)*/*2, with trips to the riskier location decreasing and trips to the safer location increasing with the perceived risk differential.

At any time *t*, there are *N*_*home*_(*t*) hosts at home, *N*_*L*_(*t*) hosts in the low *β* away location, and *N*_*H*_ (*t*) hosts in the high *β* away location. In the absence of disease (denoted with a superscript 0), hosts travel from home to away location *i* ∈ *H, L* at a rate 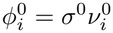, composed of the rate at which hosts leave home *σ*^0^ times the probability of visiting location *i* on a given trip 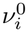. Individuals return home from location *i* at rate 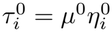, which is similarly composed of the total rate *µ*^0^ at which individuals return from trips, irrespective of origin, times the probability 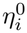 a returning individual came from location *i*. This yields the Simple Trip movement model (identical to that in Clement et al. In Press):

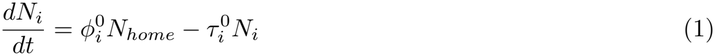

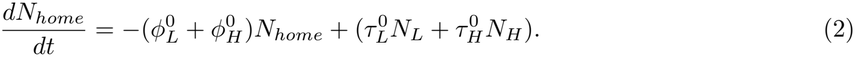

Under this model of movement, equilibrium densities are 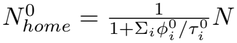 and 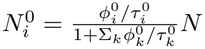. The proportion of individuals in each location at equilibrium, 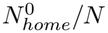 and 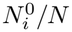, may alternatively be interpreted as the average fraction of time individuals spend at home and in each away location (Sattenspiel and Dietz 1995). The average number of trips taken per unit time for this model is 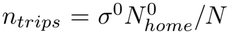

**Table 1:** A description of parameter notation used in the model. Note that the product *c*_*R*_Δ*X* is always unit-less and the units of *c*_*R*_ therefore depend on the perception variable.

| **Parameter** | **Description** | **Units** |
|---|---|---|
| *State Variables* |  |  |
| *N* | Total population size | Individuals |
| *I* | Total number of infected individuals | Individuals |
| *N<sub>home</sub>* | Population size at home | Individuals |
| *N<sub>away</sub>* | Population size away from home | Individuals |
| *N<sub>H</sub>* | Population size at the high *β* away location | Individuals |
| *N<sub>L</sub>* | Population size at the low *β* away location | Individuals |
| *N<sub>H\|away</sub>* | Proportion of individual away from home in the high *β* location | None (Proportion) |
| All subscript definitions also apply to *I* |  |  |
| *Movement Parameters* |  |  |
| *ϕ<sub>i</sub>* | Visitation rate to location *i* | (*time*)<sup>−1</sup> |
| *σ* | Total rate of leaving home | (*time*)<sup>−1</sup> |
| *ν<sub>i</sub>* | Probability of visiting location *i* on a given trip | None |
| *τ<sub>i</sub>* | Return rate from location *i* | (*time*)<sup>−1</sup> |
| *μ* | Total rate of returning home | (*time*)<sup>−1</sup> |
| *ν<sub>i</sub>* | Probability of a returning individual having come from location *i* | None |
| *n<sub>trips</sub>* | Average number of trips per infectious period | (*time*)<sup>−1</sup> |
| *Disease Parameters* |  |  |
| *λ<sub>i</sub>* | Force of infection at location *i* | (*time*)<sup>−1</sup> |
| *β<sub>i</sub>* | Transmission coefficient at location *i* | (*time*)<sup>−1</sup>(*ind*)<sup>−1</sup> |
| *γ* | Recovery rate | (*time*)<sup>−1</sup> |
| ℛ<sub>0</sub> | Global basic reproduction number | None |
| *V<sub>β</sub>* | Spatial variance in transmission coefficients | (*time*)<sup>−2</sup>(*ind*)<sup>−2</sup> |
| *p* | Transmission density-dependence | None |
| *Perception Parameters* |  |  |
| *X<sub>i</sub>* | Perceived risk at away location *i* | Varies |
| Δ*X<sub>i</sub>* | Difference in perceived risk between away location *i* and average perceived risk | Varies |
| *c<sub>R</sub>* | Strength of behavioral response in visitation rates to relative risk | Varies |
| *a<sub>k</sub>* | Reliance on local information type *k* | None |
| A superscript naught (e.g., *N*<sup>0</sup><sub>*home*</sub>) denotes a pre-disease baseline. |  |  |
| A superscript star (e.g., *N*<sup>\*</sup><sub>*home*</sub>) denotes an equilibrium value. |  |  |

## Disease Model

Following Clement et al. (In Press), we consider a susceptible-infected-susceptible (SIS) compartmental disease model coupled to the Simple Trip movement model (Figure 1b). Because the movement model is written in terms of *N*_*i*_, we track changes in *N*_*i*_ in place of changes in *S*_*i*_. The Simple Trip SIS model is then written as

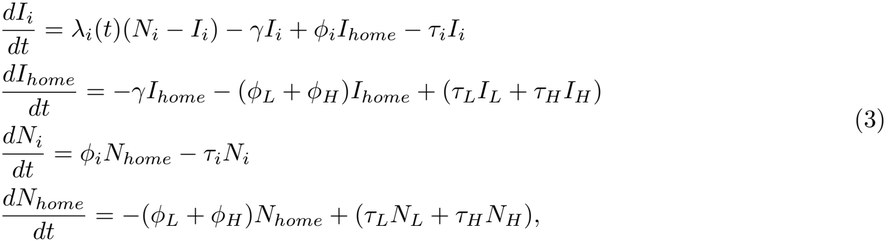

where *γ* is the rate at which infectious individuals become susceptible. The force of infection *λ*_*i*_(*t*) in away location *i* at time *t* has the following form:

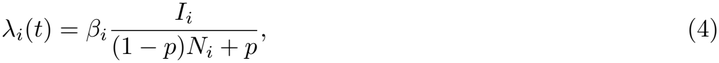

where *β*_*i*_ is the location-specific transmission coefficient and *p* is the degree to which transmission depends on host density. This functional form allows transmission mode to vary between purely frequency-dependent (*p* = 0) and purely density-dependent transmission (*p* = 1) and is derived from the generalized transmission framework of Cortez and Duffy (2021) in Supplement 1. The force of infection term at the home location is omitted because of the assumption of negligible effective contact at home (*β*_*home*_ = 0). Without loss of generality, we set *γ* = 1, which is equivalent to scaling time so that all rates are given in units per infectious duration (1*/γ*), and all transmission coefficients *β*_*i*_ are given in units per individual per infectious duration.

### Risk Response

Hosts are able to perceive differences in risk across the landscape, with each location *i* being perceived as having risk *X*_*i*_. Hosts alter their behavior based on “relative” risk, rather than “absolute” risk (Clement et al. In Press), which is that to say that they reduce trips taken to away locations perceived to have above-average risk and instead increase trips taken to away locations perceived to have below-average risk. Changes in behavior thus do not affect the total visitation rate, *σ*, and, as a consequence, the proportion of individuals at home *N*_*home*_*/N*. Rather, behavior alters the visitation probabilities, *ν*_*i*_, which depend on the risk differential, 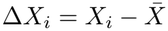. In the two patch case, this differential simplifies to the difference in perceived risk between the high and low *β* locations: 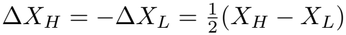.

For visitation rate, we write

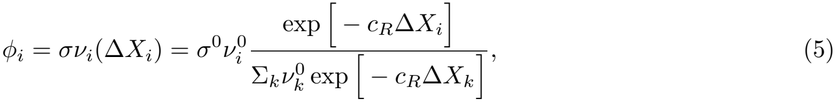

where *c*_*R*_ *>* 0 controls the relative decrease in visitation rate with perceived disease risk (“R” denoting a relative risk response); the change in *ν*_*i*_ with Δ*X*_*i*_ is standardized so that they remain probabilities (*ν*_*H*_ + *ν*_*L*_ = 1); and the rate of leaving home is constant *σ* = *σ*^0^. In the two patch case, equation 5 simplifies to a logistic function that decreases with Δ*X*_*i*_:

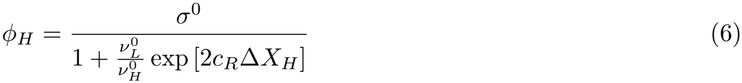

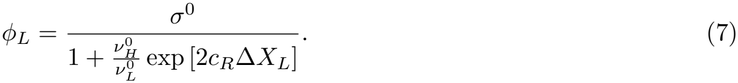

One feature of this model is that changes in visitation probability alter the total time spent away from home (and so total time exposed to the disease) whenever individuals spend different amounts of time per trip in each away location 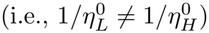. As such, behavioral shifts to reduce exposure to disease also shift total exposure to disease away from home. To remove this effect, we keep the total time spent away from home constant. We may do this by writing the return rates *η*_*i*_ as as function of perceived risk:

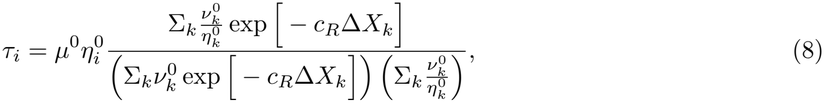

Under this model of *τ*_*i*_, the equilibrium fraction of time spent at home is then simply

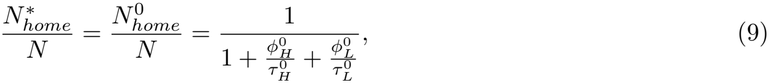

which does not depend on *c*_*R*_ or Δ*X*_*i*_. Thus, 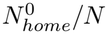 is fixed regardless of perceived risk and any behavioral responses to risk. Under this formulation, the only effect of behavioral response is to modify the proportion of trips to a specific location. The equilibrium proportion of time away from home spent in away location *i* under these assumptions is

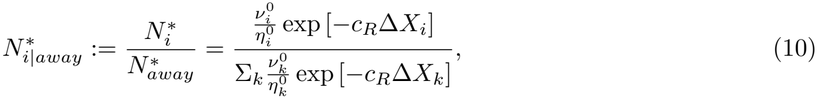

where 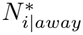 denotes that proportion of individuals in location *i* among individuals who are away from home. Equation (10) is again a logistic function of −*c*_*R*_Δ*X*_*i*_ for two patches (Figure 1E).

### Risk Perception

Let a proxy for infection risk in location *i, X*_*i*_, be defined as the product of two components — information about infection risk local to location *i, L*_*i*_, and information about global infection risk *G* — such that *X*_*i*_ = *L*_*i*_*G*. If we have two risk proxies 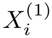 and 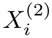 that each correspond to distinct pieces of local information, 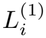 and 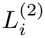 respectively, we may construct a risk proxy 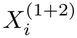 that includes both pieces of local information:

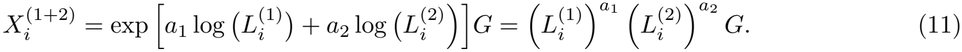

The coefficients *a*_*k*_ ∈ [0, 1] in eq. (11) denote the contribution of the k-th type of local information. When *a*_*k*_ = 1, individuals fully utilize the k-th type of local information, and when *a*_*k*_ = 0, individuals do not use it at all. Individuals do not discern or discriminate risk variation in space when both *a*_*k*_ = 0 (i.e., *X*_*H*_ − *X*_*L*_ = 0) and so they take no action in response to the disease. This process may be generalized to construct risk proxies that rely on an arbitrary number of local information types.

We focus on all pairwise combinations of three risk proxies. The three risk proxies (Figure 1c) are prevalence-based risk perception (*X*_*i*_ = *I*_*i*_*/N*_*i*_), density-based risk perception (*X*_*i*_ = *N*_*i*_*I/N*), and place-based risk perception (*X*_*i*_ = *β*_*i*_*I/N*). These were examined in isolation by Clement et al. (In Press). These risk proxies are each composed of global prevalence *G* = *I/N* times a piece of information about local conditions (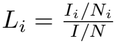, *N*_*i*_, and *β*_*i*_, respectively — the quantity 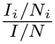 may be interpreted as relative prevalence).

We chose to combine pieces of information on the log scale (i.e., multiplicative combinations) because combinations on this scale offer intuitive biological interpretations (Figure 1d). For example, combining density and prevalence information, with *a*_*dens*_ = *a*_*prev*_ = 1, simply yields the total number of infections (*X*_*i*_ = *N*_*i*_(*I*_*i*_*/N*_*i*_) = *I*_*i*_). Likewise, combining place and prevalence, with *a*_*place*_ = *a*_*prev*_ = 1, yields a frequency-dependent force of infection (*X*_*i*_ = *β*_*i*_(*I*_*i*_*/N*_*i*_)). Combining all three information types, with *a*_*place*_ = *a*_*prev*_ = *a*_*dens*_ = 1, yields a density-dependent force of infection (*X*_*i*_ = *β*_*i*_*I*_*i*_). Following Clement et al. (In Press), we scale local density information by 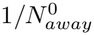 and local place information by 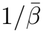, to ensure that perception is consistent across different baseline movement rates and *R*_0_ values, respectively.

### Focal parameters and model scenario

We ground our results in the focal scenario of hosts who respond to a respiratory pathogen by altering their local movement behavior (following Clement et al. In Press). Common respiratory pathogens have *ℛ*_0_ in the range of 2–3 and infectious periods in the range of 3-10 days (see table 3 in DeWitt et al. 2024). We therefore chose as baseline parameters *ℛ*_0_ = 2 and *n*_*trips*_ = 10 (or roughly 1–3 trips per day), with moderate spatial variation in transmission (*V*_*β*_ = 1). Our interest is in behaviors that only change the proportion of time spent at each away location without changing time spent at home (i.e., relative risk responses), and so we assumed individuals spend most of their time away from home 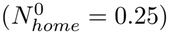. Having individuals spend more time at home would merely weaken the overall effect of behavior by lessening total exposure to the disease, but would not qualitatively change the results. Supplement 2 examines alternative scenarios in which individuals only infrequently go on trips (*n*_*trips*_ = 0.1; Figures S1,S10,S12,S11) or there is high spatial variation in *β* (*V*_*β*_ = 4; Figures S7,S9,S8). The former scenario is of particular importance because movement speed also implicitly defines the spatial scale of movement: frequent trips represent local travel while infrequent trips represent longer distance journeys.

The central parameter of interest for our results is the degree to which transmission depends on density, *p*. However, *p*’s effect on transmission is not independent of the other model parameters. For example, supplement 1 shows that the global basic reproduction number of the disease *ℛ*_0_ is a joint function of *p*, baseline time in each location 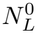 and 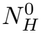, and the transmission coefficients *β*_*L*_ and *β*_*H*_. Thus manipulating *p* while holding the transmission coefficients constant will alter *ℛ*_0_. To ensure that changes in *p* only affect the density-dependence of transmission without affecting other attributes of transmission, we instead choose to manipulate *p* by holding *ℛ*_0_ and the spatial variation in transmission (*V*_*β*_) constant and then allowing *β*_*L*_ and *β*_*H*_ to freely vary with *p*. Supplement 1 derives the equations relating *p* to *β*_*L*_ and *β*_*H*_ given constant values of *ℛ*_0_ and *V*_*β*_. Additionally, we are interested in the reliance of host risk perception on each type of information (*a*_*place*_, *a*_*dens*_, *a*_*prev*_) in determining equilibrium global disease prevalence. In the first half of the results, we examine each type of information in isolation, before considering them in combination in the second half of the results.

## Results

### How does the dependence of transmission on host density affect information reliability?

The left-hand and right-hand side of the panels A–C in Figure 2 illustrate the core results of Clement et al. (In Press). When transmission is purely frequency-dependent (*p* = 0), place-based and prevalence-based perception are beneficial while density-based perception is detrimental. When transmission is purely density-dependent (*p* = 1), density-based and prevalence-based perception are beneficial while place-based perception is detrimental.

**Figure 2:**
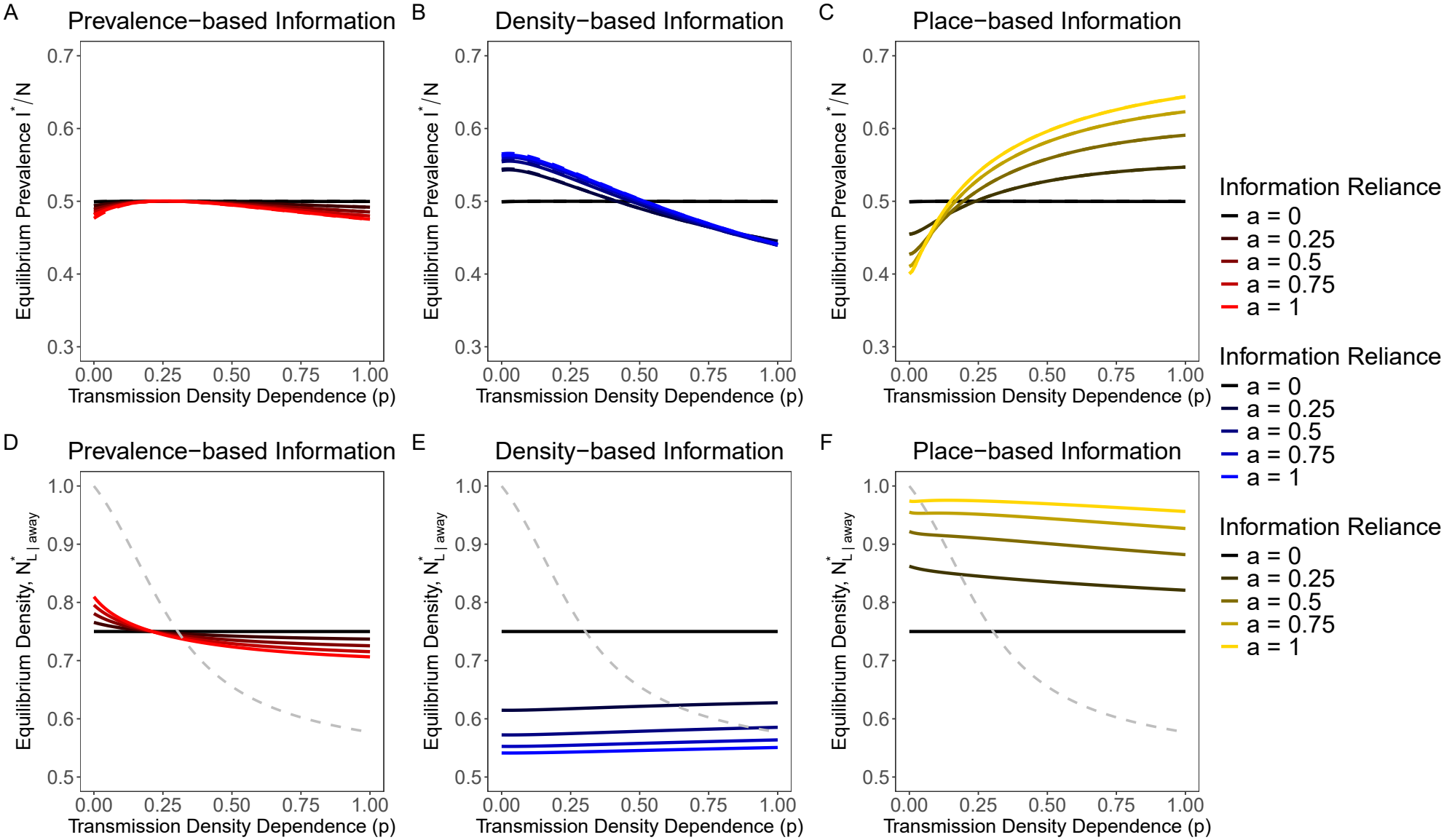
The effect of risk-averse host behavior on global equilibrium disease prevalence (top row) and equilibrium proportion of hosts in the low *β* patch (bottom row) as a function of the dependence (*p*) of transmission on host density. Colors denote host reliance on information about local prevalence (A,D), local density (B,E), and local transmission coefficient (C,F). The grey dashed lines in the bottom row denote the “optimal” proportion of hosts in the low *β* patch that minimizes equilibrium global prevalence. Unless otherwise noted, the parameters were *n*_*trips*_ = 10, 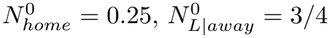, *ℛ*_0_ = 2, 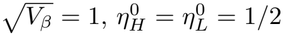, *c*_*R*_ = 10.

Between these extremes, each type of information exhibits its own idiosyncratic transition from beneficial to detrimental or vice-versa. In our baseline parameter set, prevalence-based perception is largely beneficial and becomes only weakly detrimental for small to moderate amounts of density-dependence (Figure 2a). Density-based perception switches from detrimental to beneficial around *p* = 0.5 (Figure 2b), while place-based perception switches from beneficial to detrimental with much lower contribution of density-dependence in transmission, around *p* = 0.2 (Figure 2c). However, the exact nature of how much density-dependence allows for detrimental behavior depends on the sensitivity of hosts to an information landscape *a*_*k*_ (Figure 2), movement speed *n*_*trips*_ (Figure S1), and baseline behavior 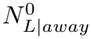 (Figures S2,S3).

To understand how these parameters shape the reliability of information, we present in the following section a conceptual framework to understand how the effects of density-dependence in transmission on prevalence emerge. The goal of this framework is not to comprehensively explain every model scenario, but rather to explain the underlying logic driving the outcomes shown in Figure 2 and in subsequent sections, so that otherwise very complex results can be rendered more understandable and interpretable.

### The potential benefits of responding to risk is determined by the difference between baseline and optimal behaviors

The ability of behavioral responses to reduce disease transmission relies on there being a disparity between what hosts would do in the absence of a response, and what hosts could do to maximally reduce disease risk. In the context of our model, behaviors that maximally reduce disease risk are defined as the sets of host behaviors that, when adopted by the whole population, result in host spatial distributions that minimize equilibrium disease prevalence. We may safely speak of equilibrium behaviors, host distributions, and prevalence, without worrying about more complex attractors, because in the present study the system reached a single, stable equilibrium for nearly all parameter values examined (strong behavioral responses to prevalence information occasionally resulted in numerical non-convergence when the denominator of *I*_*H*_*/N*_*H*_ was near zero). Because we consider only two away locations and hold constant the fraction of time spent at home *N*_*home*_*/N* , equilibrium host behavior may be described entirely in terms of the equilibrium spatial distribution it generates, which we express as the fraction of time spent in the low *β* location, 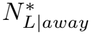. Behaviors that minimize global prevalence can therefore be formalized as the “optimal” fraction of time away spent in the low *β* location, 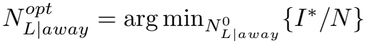.

Figure 3 illustrates how the baseline spatial distribution and the optimal spatial distribution interact to determine the possible effect of behavioral changes on prevalence. The potential benefit of responding to risk is given by the difference between the equilibrium prevalence under the baseline spatial distribution and the equilibrium prevalence under the optimal spatial distribution, 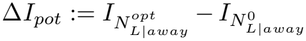 (the vertical green bar in Figure 3a). For a given baseline and optimal distribution, the set of beneficial behaviors is defined as the set of equilibrium spatial distributions that result in lower prevalence than the baseline distribution: 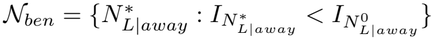. This set is represented by the horizontal green bar in Figure 3a. The set of detrimental behaviors may similarly be defined as 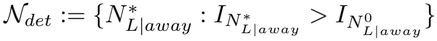 and is notably disjoint in Figure 3a (given by the horizontal red bars). Detrimental behaviors occur in two instances: First, behavioral shifts away from the optimum 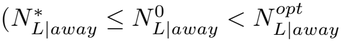 or 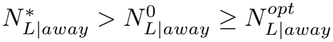; the left red bar in Figure 3a) are detrimental. Second, behavioral shifts towards the optimum that sufficiently overshoot it (the right red bar in Figure 3a) are detrimental.

**Figure 3:**
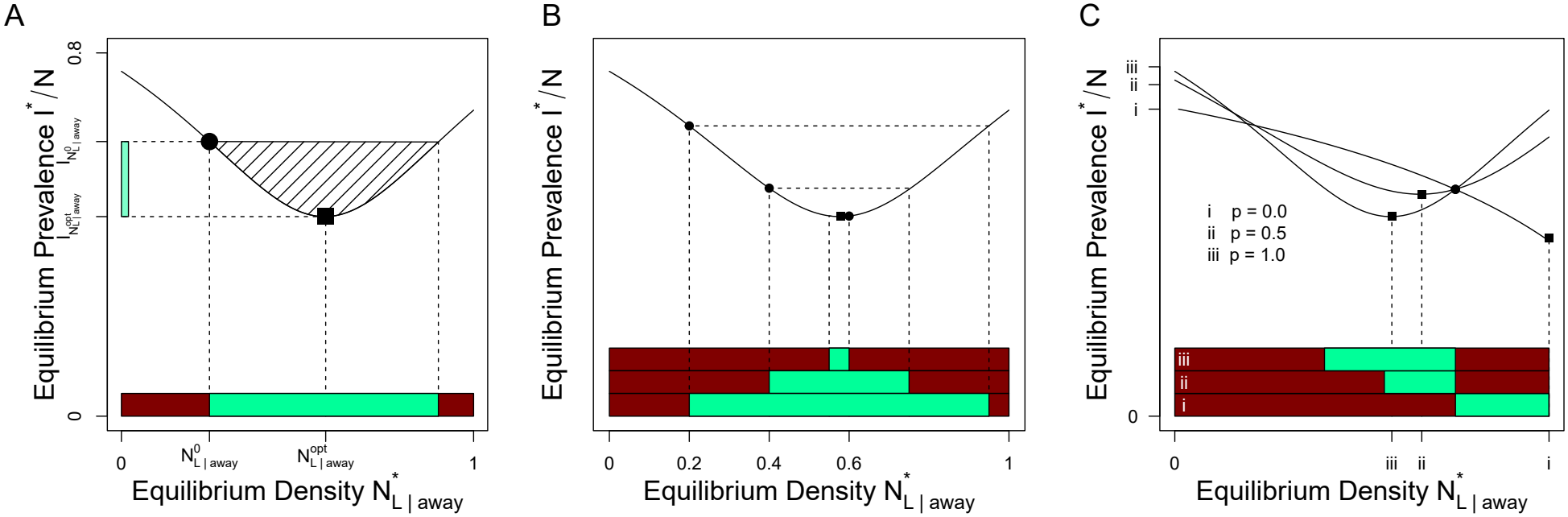
A conceptual illustration of the logic underpinning the results. A) The solid line shows the relationship between equilibrium density and global prevalence. The solid squares represent the equilibrium density that minimizes global prevalence, 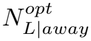. The solid circle represents the equilibrium density that is produced by the baseline behavior in the absence of risk response, 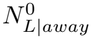. The vertical green bar is the maximum reduction in prevalence that can be achieved by changing behavior. The horizontal green bar is the range of densities that result in a decrease in prevalence relative to the baseline (equivalent to the range of beneficial behaviors). The red bars represent the densities that result in an increase in prevalence. B) As in panel A, but with multiple baseline behaviors shown. The range of beneficial behaviors decreases the closer the baseline density is to the optimum. C) As in panel A, but with different values for the dependent of transmission on density, *p*. Shifting *p* shifts 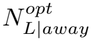, changing the range of beneficial behaviors.

Figure 3b illustrates how Δ*I*_*pot*_ and *N*_*ben*_ change as a function of baseline behavior 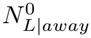. The closer the baseline is to the optimum, the smaller both the potential benefit and the range of beneficial behaviors. In the limiting case where 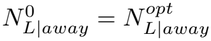, the baseline behavior is optimal and any change in behavior is necessarily detrimental. Conversely, if the baseline behavior corresponds to the global maximum of prevalence (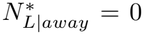 for figure 3b), any change in behavior is necessarily beneficial. This pattern relies on the presence of only a single local minimum for 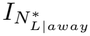 and no local maxima outside of the limiting cases of 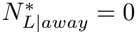 and 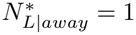, conditions that held for all parameter combinations examined in the present study. As a result, detrimental behaviors depend strongly on the baseline behavior, illustrated in Figure S2.

Figure 3c shows how the optimal spatial distribution changes as a function of transmission density-dependence, *p*. In the limit of purely frequency-dependent transmission (*p* = 0), the optimal distribution of individuals is 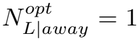, where individuals spend all their time in the low *β* location. As transmission becomes more density dependent, 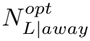 decreases towards 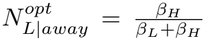 (the grey line in 2d-f). Notably, it is therefore always the case that the optimal strategy is 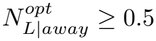. Hence, as baseline behavior approaches the scenario where individuals spend all their time in the high risk location 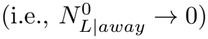, the potential for detrimental behavioral change diminishes and is relegated to overshoot. Notably, when hosts spend the majority of their time in the low transmission location (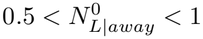, as in figure 2),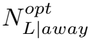 may transition from being greater than 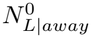 to being less than it. This has the effect of flipping the regions of *N*_*det*_ that correspond to overshooting and to moving away from the optimum. In essence, the same behavioral responses will be beneficial under some modes of transmission but detrimental for others.

### Types of information each have distinct effects on behavior

The conceptual insights illustrated in Figure 3 may be applied to Figure 2 to understand how information type affects the efficacy of risk response. Baseline behavior 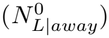 in combination with the nature of transmission density-dependence (*p*) and the spatial landscape of transmission (*β*_*L*_; *β*_*H*_) set the optimal distribution and the potential for changes from the baseline to be detrimental. Beyond that, it is a question of whether each piece of information shifts the baseline behavior towards or away from the optimum and, if information causes a shift toward the optimum, is there a potential for overshooting the optimum?

Place-based perceptions of risk are driven by the spatial variation in transmission coefficient, scaled by the global disease prevalence 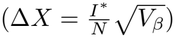. The resulting behavioral responses will always lead individuals to reduce the proportion of their time spent in the high *β* location (Figures 2f,S3c), thereby increasing *N*_*L*|*away*_ relative to baseline. When individuals initially spend most of their time in the high *β* location (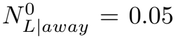 and 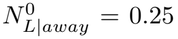), this behavioral response is always beneficial (the first two panels of Figures S2c,S3c). When individuals split their time evenly between the two away locations, however, strong reliance on place information causes individuals to overshoot the optimal spatial distribution when transmission is density-dependent (the third panel of Figures S2c,S3c). When individuals spend most of their time in the low *β* location, place-based perception causes behavioral responses not only to overshoot, but to go in the wrong direction when transmission is even moderately density-dependent (Figures 2c). When individuals spend almost all of their time in the low *β* patch, there is minimal behavioral response, because individuals already believe that they are minimizing their infection risk (the fifth panel of Figures S2c,S3c).

Density-based perception causes hosts to avoid locations with many other hosts, which has the cumulative effect of equalizing host density in space (Figure S3b). Hence, when 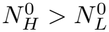 hosts respond by spending more time in the low *β* location, and when 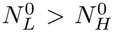 hosts respond by spending more time in the high *β* location. Whether these responses are beneficial again depends on baseline relative to the optimum. If baseline individual behavior is to spend most of their time in the high *β* patch, avoiding hosts is always beneficial (the first two panels of Figures S2b,S3b). When individuals split their time evenly between the two away locations, however, there is no difference in density between the two away locations, and individuals do not change their behavior (the third panel of Figures S2b,S3b). When individuals spend most of their time in the low *β* location, density information is beneficial when transmission has a large density-dependent component because the optimal distribution is below the baseline, but detrimental when transmission depends weakly on density because 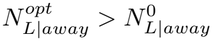. Note that density-based perception can never lead behavior to overshoot the optimum when 0.5 ∈ *N*_*ben*_ because stronger behavioral response leads to values of 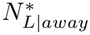 closer to 0.5.

The asymmetric effect of *p* on place and density information can be explained by the fact that risk responses have the highest risk of overshooting the optimum when 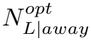 and 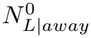 are very close in value. Denote *p*_*switch*_ the value of *p* such that 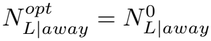 (the intersection of the black and gray lines in Figure 2). When *p* is slightly less than *p*_*switch*_, a density-based response will be in the wrong direction, while a place-based response will tend to overshoot. When *p* is slightly more than *p*_*switch*_, this pattern is reversed with place-based responses pointing in the wrong direction and density-based responses tending to overshoot. Thus the asymmetry between the two information types observed in Figure 2 is driven by a small region around *p*_*switch*_ — a region that increases with *a* — in which both kinds of information produce detrimental responses.

While place and density information provide consistent, directional signals, prevalence information does not. This is because the location with higher prevalence is contingent on nonlinear transmission dynamics. To get a sense of how prevalence-based perception affects the spatial distribution of hosts, we examine the risk differential between locations when the behavioral response is very small (*c*_*R*_ ≪ 1), such that 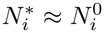 and 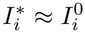 (where 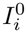 denotes the equilibrium infectious density of location *i* in the absence of a behavior response). Risk differentials in this limiting case provide the directionality of host responses, without necessarily revealing the magnitude of the response.

Figure 4 illustrates how the prevalence differential (i.e., the signal of prevalence information) changes for different modes of transmission (*p*), movement speed *n*_*trips*_, and the baseline distribution of host density 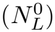. Notably, there is an interaction between baseline behavior 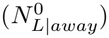 and transmission density-dependence (*p*). When hosts spend the majority of their time in the high *β* location (black lines of Figure 4), 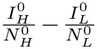 is always positive. As such, individuals perceive that they can reduce risk by increasing time spent in the low *β* location. By contrast, when hosts spend most of their time in the low *β* location (gray lines of Figure 4), 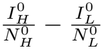 is still positive when transmission is highly frequency-dependent, but becomes negative as the density-dependent component of transmission increases. Thus, individuals perceive they can reduce risk by increasing their time spent in the low *β* location when transmission is largely frequency-dependent, but increasing their time spent in the high *β* location if transmission has a strong component of density-dependence. The differential in prevalence is largest under slow movement and predictably declines for more frequent trips per unit time. In the limit of very fast movement, prevalence equalizes in space, regardless of the transmission mechanism. As such, prevalence-based responses to disease risk will be largest under relatively slow movement.

**Figure 4:**
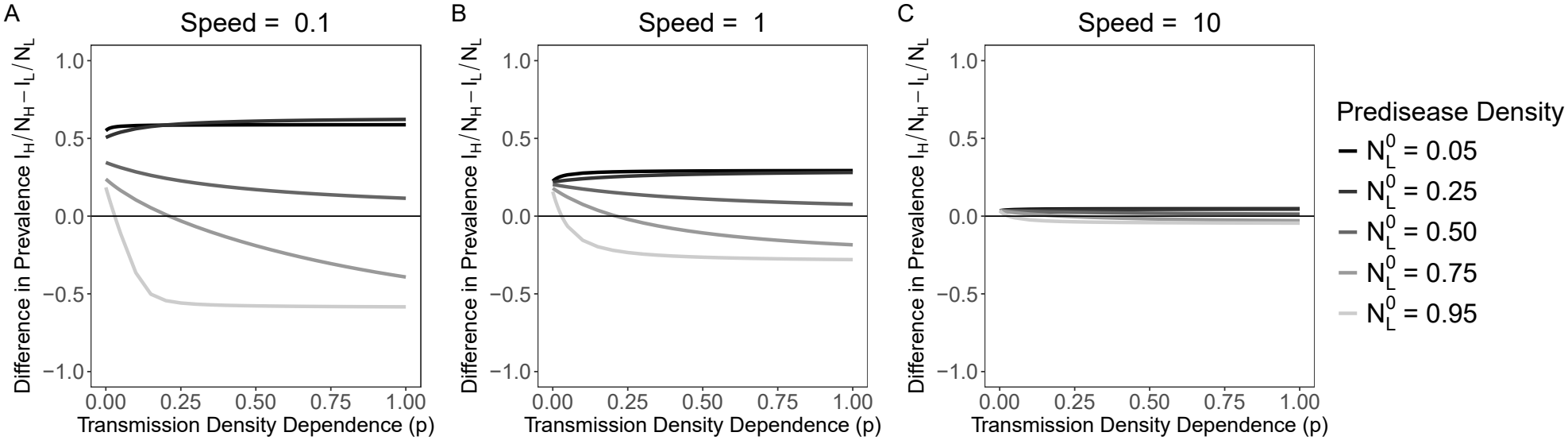
The difference in prevalence between the high and low *β* patches in the absence of risk-averse host behavior as a function of the dependence (*p*) of transmission on host density for low (A), intermediate (B), and fast (C) movement speeds, given as the average number of host trips per infectious duration. Colors represent the baseline proportion of hosts in the low *β* patch 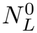. Unless otherwise noted, the parameters were 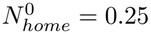, *ℛ*_0_ = 2, 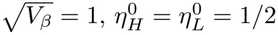.

Figure 2d confirms the intuition provided above. The behavioral response switches direction at the same value of *p* that the 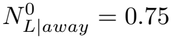 line in Figure 4 changes sign, independent of the weight placed on the risk proxy (0.75 is the value of 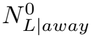 used in figure 2). Because the directional effect of prevalence-based perception is context dependent, this risk proxy is beneficial over the vast majority of parameter space, save for a narrow range (*p* ∈ [0.22, 0.28] for Figure 2a) in which prevalence-based perception marginally increases global prevalence by causing a slight behavioral shift away from the optimum. This increase in prevalence, however, is less than 0.001. While the effect of prevalence information is stronger at slower movement speeds (S1; see also Clement et al. In Press), the qualitative patterns are unchanged.

### When can combining information change the outcome of risk-averse behavior?

The effect of using multiple information types follows directly from the logic presented in the previous section. When baseline behavior is far from optimal — i.e., when hosts favor the high *β* location — nearly all behavioral responses are beneficial and so there is no detrimental behavior to be “fixed” by additional information. Behavioral responses are almost always beneficial because all risk proxies point in the correct direction and overshoot is rare (Figures S4, S5, and S6, note the figure legends). This occurs regardless of whether hosts use a single piece of information (which can be seen by looking along the axes in the contour plots of the referenced figures) or two pieces of information (anywhere in the interior of the contour plots). Though it was possible for behavioral responses to cause 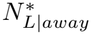 to exceed 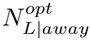, in the vast majority of cases this only diminished the effectiveness of behavior in reducing global prevalence rather than constituting a true overshoot (i.e., resulted in behavior that increased global prevalence; see Figure S6 for the exception).

When baseline behavior is closer to optimal — i.e., when individuals favor the low *β* location — hosts reliant on a single information type can exhibit detrimental behavior, either by overshooting the optimum or responding in the wrong direction. Adding other information types can “fix” this behavior, just as adding misleading information can “break” an otherwise accurate risk proxy (Figure 5a, e.g., when *p* = 0 or *p* = 1). In the case of place-based and density-based perception, the two sources of information moderate each other’s detrimental effects. By leading individuals to spend time more evenly in both locations, density information counteracts the greater time spent in the low *β* location associated with relying on place information (Figure 5b), preventing behavioral responses from overshooting the optimum. Similarly, by causing hosts to perceive the low *β* location as safe, place information counteracts the tendency of density information to cause hosts to respond in the wrong direction. However, the balance between place-based and density-based perception is not symmetric under the baseline parameter values. When density information is heavily utilized, using place information to an equivalent degree neither fixes detrimental behavior when density information is misleading, nor breaks beneficial behavior when density information is accurate (Figure 5a).

**Figure 5:**
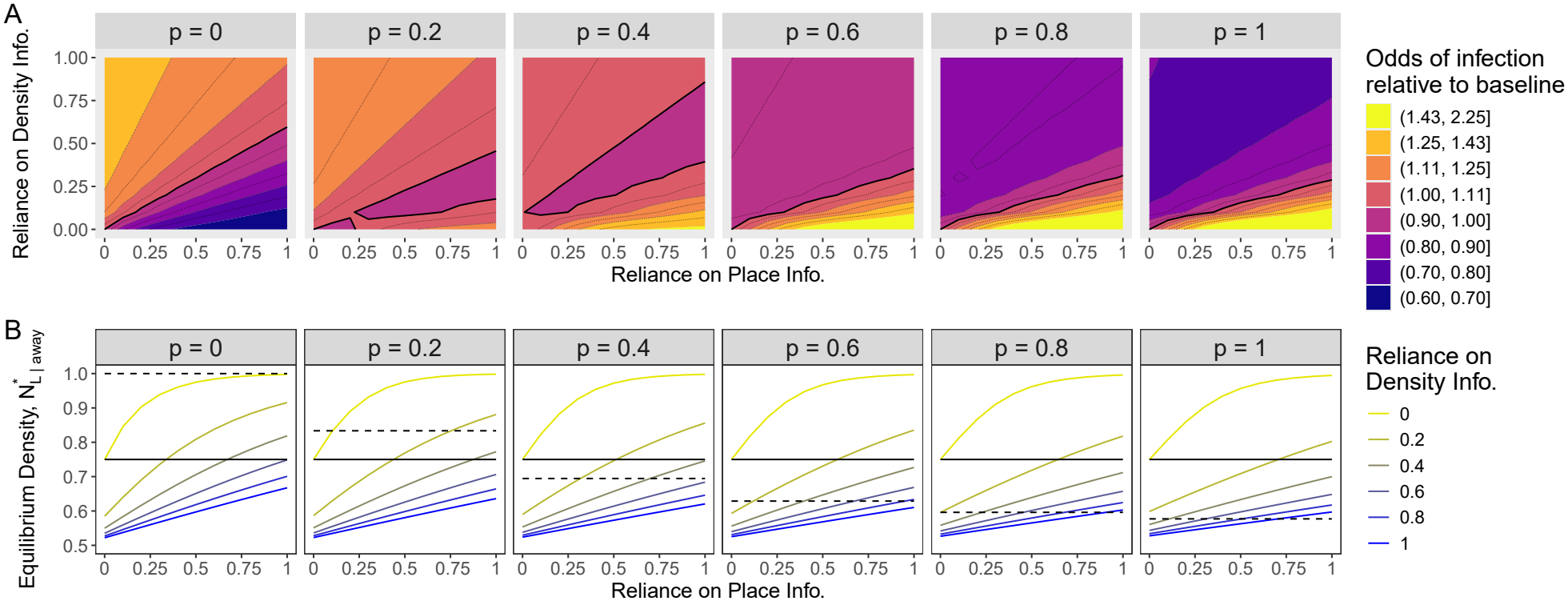
The combined effect of place and density information on movement and disease prevalence. A) Contour plots of the odds of a randomly chosen individual being infected relative given risk-averse behavior relative at equilibrium to the baseline case with no risk-averse behavior, given as a function of host reliance on place information (x-axis) and density information (y-axis). Lines represent the dividing lines and midpoints for each color bin. The thick black line separates beneficial behavioral responses (odds *<* 1) from detrimental behavioral responses (odds *>* 1). B) Equilibrium proportion of hosts in the low *β* patch as a function of reliance of place information (x-axis) and density information (colors). The black line gives the proportion in the absence of risk-averse behavior while the dashed line gives the distribution of hosts that minimizes global equilibrium prevalence. Lines in the panels of B correspond to horizontal slices in panels of A. Unless otherwise noted, the parameters were *n*_*trips*_ = 10, 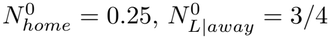, *ℛ*_0_ = 2, 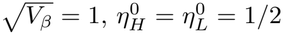, *c*_*R*_ = 20.

Because the range of beneficial behavioral responses, *N*_*ben*_, is defined by the distance between the baseline and the optimum, when baseline behavior is almost optimal (e.g., *p* = 0.4 in Figure 5), *N*_*ben*_ is small and any large change in behavior will either shift the spatial distribution away from the optimum or overshoot the optimum. As a result, relying too heavily on either place or density information can lead to detrimental responses, and beneficial responses are only possible when the effects of place- and density-based behavior balance each other out (Figure 5b, again at *p* = 0.4). However, even when a behavioral response is beneficial, it provides only a modest reduction in global prevalence. The exact relationship between baseline and optimal behavior depends on the model parameters (e.g., compare Figure 5 to Figure S7), but this underlying logic can be used to understand the results in all cases.

Prevalence-based perception is generally beneficial or neutral when added to other types of information, consistent with its reliability when considered alone (Figures 6a and 7a). Because prevalence-based perception consistently causes individuals to adjust their space use toward the optimal distribution (Figures 6b and 7b), it can partially offset the detrimental effects of other type of information. Note, however, that the corrective effect of using prevalence information weakens with faster movement speed (Figures 7 and 6; the effect is more situational when movement speed is slow, Figures S11 and S12).

**Figure 6:**
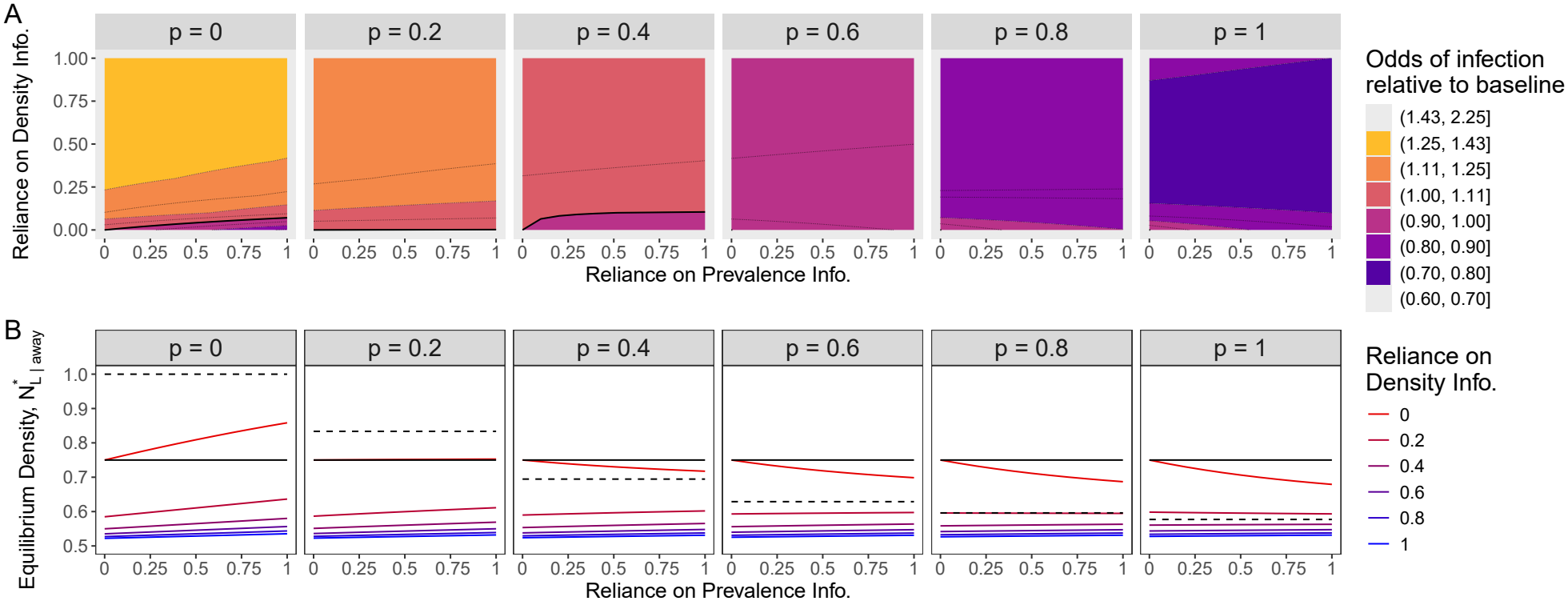
The combined effect of prevalence and density information on movement and disease prevalence. A) Contour plots of the odds of a randomly chosen individual being infected relative given risk-averse behavior relative at equilibrium to the baseline case with no risk-averse behavior, given as a function of host reliance on prevalence information (x-axis) and density information (y-axis). Lines represent the dividing lines and midpoints for each color bin. The thick black line separates beneficial behavioral responses (odds *<* 1) from detrimental behavioral responses (odds *>* 1). B) Equilibrium proportion of hosts in the low *β* patch as a function of reliance of prevalence information (x-axis) and density information (colors). The black line gives the proportion in the absence of risk-averse behavior while the dashed line gives the distribution of hosts that minimizes global equilibrium prevalence. Lines in the panels of B correspond to horizontal slices in panels of A. Unless otherwise noted, the parameters were *n*_*trips*_ = 10, 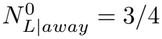, *ℛ*_0_ = 2, 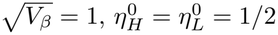, *c*_*R*_ = 20.

**Figure 7:**
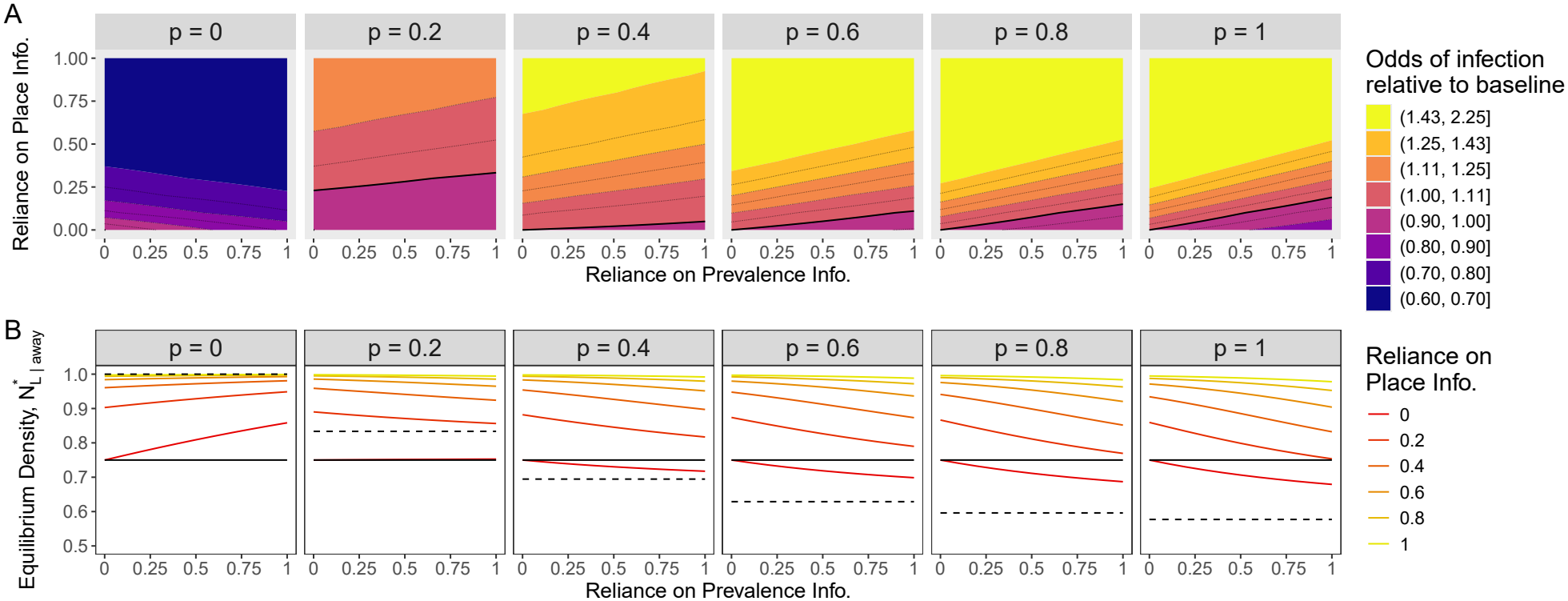
The combined effect of prevalence and place information on movement and disease prevalence. A) Contour plots of the odds of a randomly chosen individual being infected relative given risk-averse behavior relative at equilibrium to the baseline case with no risk-averse behavior, given as a function of host reliance on prevalence information (x-axis) and place information (y-axis). Lines represent the dividing lines and midpoints for each color bin. The thick black line separates beneficial behavioral responses (odds *<* 1) from detrimental behavioral responses (odds *>* 1). B) Equilibrium proportion of hosts in the low *β* patch as a function of reliance of prevalence information (x-axis) and place information (colors). The black line gives the proportion in the absence of risk-averse behavior while the dashed line gives the distribution of hosts that minimizes global equilibrium prevalence. Lines in the panels of B correspond to horizontal slices in panels of A. *n*_*trips*_ = 10, 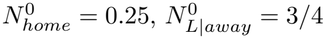, *ℛ*_0_ = 2, 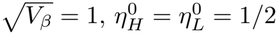, *c*_*R*_ = 20.

## Discussion

Clement et al. (In Press) identified scenarios in which changes in host movement in response to information about disease risk could potentially be detrimental (i.e., behavioral changes that increase, rather than decrease infection risk and overall disease prevalence). This work made two critical assumptions we relaxed here. First, disease transmission was assumed to be either strictly frequency-dependent or strictly density-dependent. Second, hosts were assumed to rely on only a single piece of information. In this study, we sought to determine whether such detrimental behavior required two assumptions. To this aim, we modeled transmission along a continuous gradient between frequency- and density-dependent transmission, and we allowed hosts to use combinations of informational cues. With this extended model, we asked whether detrimental behaviors were robust to more general modes of transmission, and whether detrimental behavior arising from use of single information types could be “fixed” by adding an additional, more reliable information type (and also whether beneficial behavior could be “broken” by adding unreliable information types).

Our results show that detrimental behaviors still occur under more general forms of transmission (Figure 2) and that transmission intermediate between pure frequency- and pure density-dependent transmission revealed model behavior not seen in either extreme (e.g., Figure 5). Second, we found that detrimental behaviors can result even when hosts use multiple sources of information in their decision-making (Figures 5, 6, and 7) and, indeed, incorporating additional information can sometimes result in worse host decisions (e.g., adding place information to density information in the first panel of figure 5a).

Whether information cues (either in isolation or in addition to other informational cues) reduce or increase disease prevalence relies on a host of contingencies. We suggest these contingencies include three critical components: (1) the optimal movement behavior of hosts, (2) the movement behavior pre-disease (the baseline behavior), and (3) the direction of behavioral change that hosts believe will reduce infection risk given one or more information types. Behavior is reflected in our model by population distributions in space (see e.g., Figure 2). In the simple case of two alternative locations to visit during a trip, the proportion of time spent in a location is sufficient to characterize this distribution (as the total time spent away from home is fixed). The position of the baseline spatial distribution relative to the optimal distribution sets the potential for beneficial versus detrimental behaviors (see Figure 3). Beneficial behaviors occur when information causes a movement response that is closer to the optimum than baseline, and detrimental behaviors occur when information causes a movement response either away from the optimum or in the direction of the optimum but with magnitude that sufficiently overshoots the optimum. This explains why the same information type is beneficial under some baseline behaviors and detrimental in others.

The optimal distribution of individuals in space is determined by the nature of disease transmission, including factors such as spatial variation in transmission and host movement speed. Above all, the dependence of transmission on host density plays a critical role in the optimum and in mediating the potential for behavioral changes to reduce transmission. For example, the optimum predictably moves as a function of the degree to which transmission is density dependent (Figure 2d-f), explaining how the same behavioral responses can shift from being beneficial to detrimental (and vice versa) as the dependence of transmission on density changes (e.g., Figure 2a-c).

Each piece of information has a predictable effect on behavior that remains predictable even when an individual relies on multiple pieces of information: Place information causes hosts to spend more time in the low *β* location while density information causes hosts to distribute themselves more evenly across space. Prevalence information leads to more subtle responses that often result in behavior close to (but not always equal to) the optimal spatial distribution. Because the optimal spatial distribution changes with transmission mode, whereas each type of information provides a consistent signal of risk across scenarios, we found cases in which all three information types are detrimental (although prevalence information is only ever weakly detrimental). Similarly, the effect of combining information types depends heavily on transmission mode. For example, density information can both “fix” detrimental responses and “break” beneficial responses that rely on place information, while place information only sometimes does the same for responses that rely on density information.

### Model extensions and future directions

While we included more generality than in our prior study, a remaining question is whether the simplifying assumptions and relatively well-behaved dynamics of our model limits the applicability of our results to models with more complex movement behaviors and infection dynamics. For example, the fact that system dynamics converged to equilibrium in all but a few cases (not shown) allowed us to easily optimize over a well defined surface of equilibrium prevalences that yielded single local minima. Further, a one-to-one correspondence between host behavior and host spatial distribution meant that we could use, e.g., the equilibrium spatial distribution that minimized disease prevalence as a stand-in for the optimal behavior.

While other models may be too complex to analyze in this way, we believe that the underlying logic of our results can still be of use. Other non-equilibrium dynamics will still have optima, although some care may be needed in choosing an objective function relevant to disease dynamics over which to minimize. Similarly, more complex spatial environments (e.g., continuous space, more than two patches) introduce complexities in identifying the optimal host distribution(s) and determining local versus global optima, but the benefit or detriment of a change in host distribution is still determined by the topography of global prevalence (or some other objective) as a function of host distribution. And last, while a one-to-one mapping between behavior and host distribution may not be common, as long as the mapping is known, it can be used to identify host behaviors that result in detrimental host spatial distributions.

Other model assumptions warrant further investigation. For example, we assumed all hosts respond identically to disease risk. A natural extension is to allow for infected and susceptible hosts to respond differently to disease risk, as host activity level is commonly observed to change with infection status (Stockmaier et al. 2021; Townsend et al. 2020). A first-order approximation for this kind of heterogeneity assumes that a fraction of the population, rather the entire host population, behaviorally responds to disease risk. This may be thought of as reducing the value of the behavioral sensitivity parameter, *c*_*R*_, or the information reliance parameters *a*_*k*_, which tends to decrease the overall effect of behavior (e.g., Figure 2). However, other assumptions, when relaxed, may counteract this effect. We motivated the model with respiratory diseases and assumed all hosts are symptomatic, but asymptomatic transmission can be common for some diseases (most notably for SARS-CoV-2; Ravindra et al. 2022; Subramanian et al. 2021). Including presymptomatic and asymptomatic individuals is likely to make infected hosts respond as susceptible hosts (since they are unaware of their “silent” infectiousness), suggesting *c*_*R*_ (or *a*_*k*_) may not decline as much for diseases with substantial silent transmission (although more complex dynamical processes may be at play). Additional between-individual differences (e.g., those related to culture, disease aversion, and reliance on information) will undoubtedly have more complex effects beyond our model, but whose integration is likely to be fruitful grounds for future study.

### Behavior, utility, and information-processing

Our model relies on a phenomenological approach that takes host behavioral responses as fact without modeling the underlying psychological, sociological, and economic processes that motivate host behavior. This approach is well suited to our aim of determining the population-wide consequences of particular behavioral responses, which may be well- or poorly-informed, but does not offer insight into the origin of those behaviors. The question of why hosts behave in the ways that they do is most commonly addressed using a different class of models, “rational-epidemic” models. Such approaches treat individuals as utility-maximizing agents whose utility may incorporate a wide variety of psychological and sociological factors that affect behavior (Eksin et al. 2017; Fenichel 2013; Fenichel et al. 2011; Morsky 2025; Morsky et al. 2023; Schnyder et al. 2025; Zhang et al. 2013). These approaches are primarily concerned with the costs and benefits of individual choices, with collective behavior emerging as a result.

The key motivating difference between our approach and utility-based models is best illustrated in terms of the risk perception framework proposed by Wei and Ren (2026), which postulates three clusters of enabling conditions (termed “gates”) necessary for risk perception to translate into protective action during a public health emergency. These are 1. the trust gate, comprised of factors that determine “whether information, recommendations, and warnings are treated as legitimate and action-worthy”, 2. the efficacy gate, comprised of factors that determine “whether accepted guidance can be translated into feasible and correctly implemented action”, and 3. the information gate, comprised of factors which determine “whether people can form and maintain usable beliefs under the cognitive and social conditions in which information circulates”. Utility-based approaches primarily address questions that fall under the efficacy gate: given that individuals correctly recognize the negative utility of being infected, when is the adoption of a protective behavior impeded by its other associated costs? The core question of the present study, however, clearly falls under the information gate: although we do not explicitly consider how the information environment shapes which pieces of information hosts rely upon to make decisions, we ask what are the downstream consequences of different modes of information utilization that might arise when perfect information is either unavailable or requires too much effort to gather and synthesize.

A synthesis between our approach and that of rational-epidemic models has the potential to be a fruitful line of research, as the inclusion of a noisy or hostile information environment could result in scenarios not otherwise possible in conventional utility models. For example, hosts may actually benefit from strong constraints on their ability to respond to perceived risk if these constraints prevent misinformed responses. Similarly, hosts may end up in a “worst of both worlds” scenario if they are willing to pay substantial utility costs to minimize their perceived disease risk but end up exhibiting detrimental behavior due to poor information (for examples of misinformed behaviors during the COVID-19 pandemic, see Hansson et al. 2021; Perlis et al. 2023). A takeaway lesson from different modeling approaches is that the typical assumption of phenomenological compartmental models—that behavioral feedbacks directly translate cases or prevalence into reductions in disease transmission (reviewed in LeJeune et al. 2025)—may fall short in many layers of the information-behavior process, including information availability, information reliability, and action taken based on that information.

Just as information processing theory can provide a useful framework for conceptualizing the role of different behavioral-epidemiological models, the results of behavioral epidemiological models can also prove informative for information processing theory. Our results, for example, support the common claim that heuristic information processing tends to result in responses of more variable quality than does systematic information processing (reviewed in Griffin et al. 2013). To wit, systematic information processing involves spending high cognitive effort to synthesize and evaluate a wide range informational cues, while heuristic information processing involves relying on simpler behavioral heuristics that minimize cognitive effort and resources (Eagly and Chaiken 1993; Griffin et al. 2013; Wei and Ren 2026). Place and density information lend themselves to these simpler heuristics (“avoid dangerous places” or “avoid people”), while prevalence information is more contextual, requiring hosts to assess and keep track of case rates across multiple locations. In isolation, prevalence information rarely results in detrimental behavior (and when it does, it is of negligible effect), while place and density information yield behavior that ranges from highly beneficial to highly detrimental, depending on the context (e.g., Figure 2).

Our results underscore the idea that information gathering and selective evaluation on the part of the host is required to navigate context-dependent disease outcomes: i.e., systematic information processing. Indeed, the observation that utilizing additional information may lead to worse risk responses is supported by psychological studies from the COVID-19 pandemic. Alabri (2025) found that while individuals who had both high passive exposure to information about COVID and actively sought more information tended to be well informed, individuals with high passive exposure who did not actively seek out more information were more susceptible to misinformation than individuals who both had low passive exposure and were not information seeking.

This is important because there is evidence from the COVID-19 pandemic that messaging fatigue — a state of information avoidance induced by repeated, redundant messaging — can also lead to greater reliance on heuristic processing (e.g., Hwang et al. 2023). Existing behavioral-epidemiological models that examine fatigue during the COVID-19 pandemic focus on adherence fatigue — the reduction in frequency with which an (often mandated) protective behavior is adopted — rather than messaging fatigue (De Meijere et al. 2021; Harris et al. 2023; Pant et al. 2024; Weitz et al. 2020). However, when behaviors are contextually beneficial (as with movement behavior), messaging fatigue may lead to a change, not in the propensity to respond to risk, but in which response is carried out. Thus, adherence fatigue and messaging fatigue may have qualitatively different impacts on disease transmission.

## Conclusion

Our findings highlight the importance of interactions between the nature of disease transmission and host information processing in driving disease dynamics when hosts respond to disease risk by altering complex behaviors such as travel. Using accurate information, such as publicly reported case numbers, is not sufficient to ensure beneficial behavior if hosts also integrate other, less accurate forms of information. It is therefore important to develop theory that better integrates epidemiological modeling with information processing frameworks developed in the social sciences to assess how much of the complexity involved in human information environments is necessary to accurately inform disease models.

## Author Contributions

Conceptualization: all authors. Data Curation: DTC. Formal Analysis: DTC. Methodology: All authors. Funding Acquisition: NWR, NAK, OS, RDH. Software: DTC. Supervision: NAK. Visualization: DTC. Writing – Original Draft: DTC, NAK. Writing – Review and Editing: all authors.

## Data/Code Accessibility Statement

The model scripts and output files are available on Zenodo at https://doi.org/10.5281/zenodo.25314259.

## Supplement 1: Derivation of Disease Transmission

We derive the disease transmission function used in our model from Cortez and Duffy (2021), who present a unified transmission model that allows for environmental, density-dependent, and frequency-dependent disease transmission. They begin with a multi-species, single-patch SIS model with environmental transmission, tracking the density of infectious propagules in the environment *P*. Infected individuals excrete propagules at rate *χ*, while infected and susceptible individuals uptake propagules at rate *u*_*S*_ and *u*_*I*_ , respectively. Reproduction and competition is given by the function *F* (*S, I*), uninfected individuals die at rate *m*, infected individuals die at rate *µ* + *m*, and propagules in the environment degrade at rate *δ*. Simplifying to a single species model yields the equations

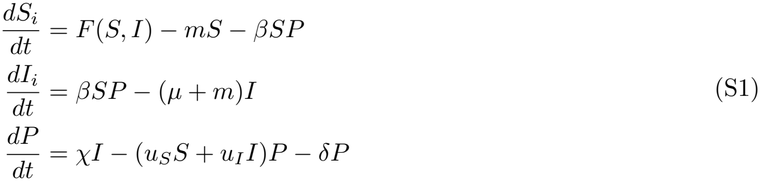

Because our Simple Trip model is human-oriented, we may discount demographic factors such as reproduction (*F*) and mortality (*m* and *µ*). We then directly incorporate the environmental transmission mechanism of the Cortez and Duffy (2021) model into the Simple Trip SIS model by setting the force of infection to *λ*_*i*_ = *β*_*i*_*P*_*i*_ and inserting the propagule equation into the system of equations given in equation 3 of the main text:

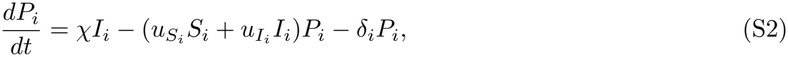

where propagule degradation rate may vary across space, but host update rate does not.

Cortez and Duffy (2021) then derive an equation for direct transmission from the propagule equation by assuming that either host excretion rates or propagule degradation rates are large relative to the rate of infection (and in our case, also the rate of movement) so that there is a timescale separation between propagule and infection dynamics and propagule density can be assumed to be at equilibrium with respect to infection dynamics.

Setting 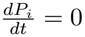 and solving for *P*_*i*_ yields 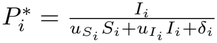. We may then simplify by assuming that susceptible and infectious individuals uptake propagules at the same rate:

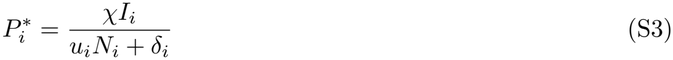

where 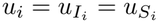. Plugging S3 into the force of infection then yields

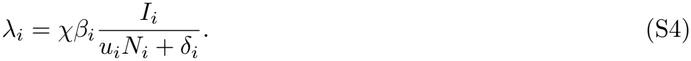

Transmission is therefore purely frequency-dependent in the limit of high propagule excretion rate and high propagule uptake rate, while transmission is purely density-dependent in the limit of high propagule excretion rate and high propagule degradation rate.

The remaining challenge is to determine how to manipulate parameters *β*_*i*_, *u*_*i*_, and *δ*_*i*_ to scale between frequency- and density-dependent transmission, while maintaining the ability to compare model results under different transmission modes. We chose to do this by holding constant global basic reproduction number *ℛ*_0_ and variation in transmission coefficient *V*_*β*_, similar to Clement et al. (In Press). As a consequence of using variance in *β* as our primary measure of spatial variation in transmission, we assume that propagule uptake and degradation rates are constant across space (*u*_*L*_ = *u*_*H*_ := *u* and *δ*_*L*_ = *δ*_*H*_ := *δ*). This also frees us from having to worry overmuch about the biological interpretations of spatial variation in *u* and *δ*, which are less clear in the limit of direct transmission than they are in the case of environmental transmission.

We can then scale between frequency- and density-dependent transmission by setting *u* = *u*_0_(1 − *p*) and *δ* = *δ*_0_*p*, where *p* is a latent parameter controlling the degree to which disease transmission depends on host density, with purely frequency-dependent transmission at *p* = 0 and purely density-dependent transmission at *p* = 1. Because we scale transmission coefficients *β* so that *V*_*β*_ and *R*_0_ are held constant as we vary *p* (see below), we may set *u*_0_ = *δ*_0_ = *χ* = 1 without loss of generality.

The remaining task is to derive equations for *β*_*L*_ and *β*_*H*_ as functions of *V*_*β*_, *R*_0_, and *p*. The expected number of propagules excreted by a host during the course of infection is *χ/γ*, the probability a given propagule is taken up by a host is 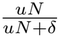, and the probability that a propagule taken up by a host results in infection is *β/u*. The basic reproduction number of the disease in location *i* is then equal to

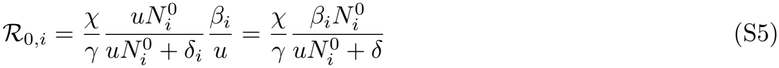

and the global basic reproduction number is

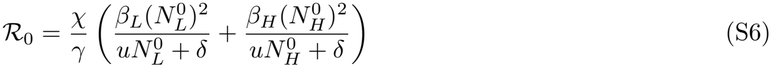

The average of *β*_*j*_ is given by 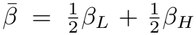 and the spatial variation of *β*_*j*_ is given by 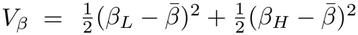. Note that 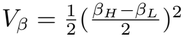 such that the difference in transmission coefficients between the high and low *β* location is 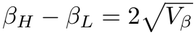.

Expressing the equation for *ℛ*_0_ in terms of *β*_*H*_ yields

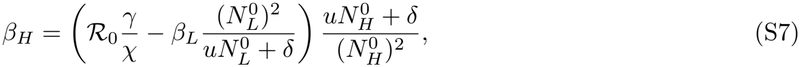

which may then be substituted into the equation for 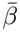 to give

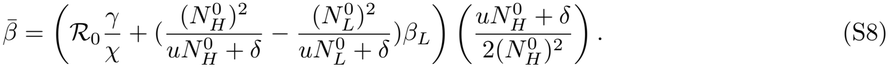

The equation for 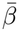 may then be substituted into the equation for *V*_*β*_ to yield

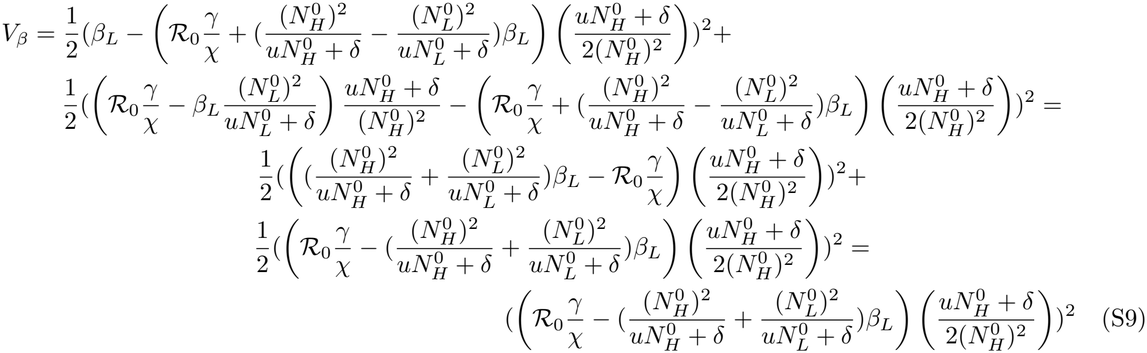

Solving for *β*_*L*_ yields

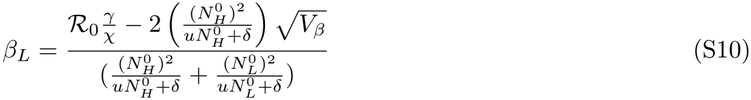

and by symmetry *β*_*H*_ equals

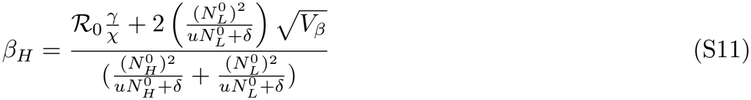

for which we may then substitute *u* = 1 − *p, δ* = *p*, and *χ* = 1.

## Supplement 2: Supplementary Figures

### S2.1 Single information types

#### S2.1.1 Slow movement, *n*_*trips*_ = 0.1

In figure S1 we show the equivalent of figure 2 when, instead of 10 trips per infectious duration (*n*_*trips*_ = 10), there are 0.1 trips per infectious duration (*n*_*trips*_ = 0.1). Because the rate of movement carries an implied spatial scale of movement — with, e.g., *n*_*trips*_ = 10 representing frequent, small-scale trips — when movement rate is *n*_*trips*_ = 0.1, trips represent infrequent, but potentially long-distance, travel. Comparing figures 2 and S1 shows that our results generally hold in this alternative, larger-scale movement regime. However, there are two important differences to note. The first is that the optimal spatial distribution 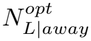 shows a near linear relationship with *p* in Figure S1, whereas in figure 2 the relationship is convex, showing that movement rate *n*_*trips*_ has a noticeably effect on the optimum distribution. Second, prevalence-based information induces much strong behavioral responses in Figure S1d than in Figure 2d, illustrating the finding of Clement et al. (In Press) that prevalence homogenizes across space — and hence the difference in prevalence between the high and low *β* locations goes to zero — when movement is very fast.

**Figure S1:**
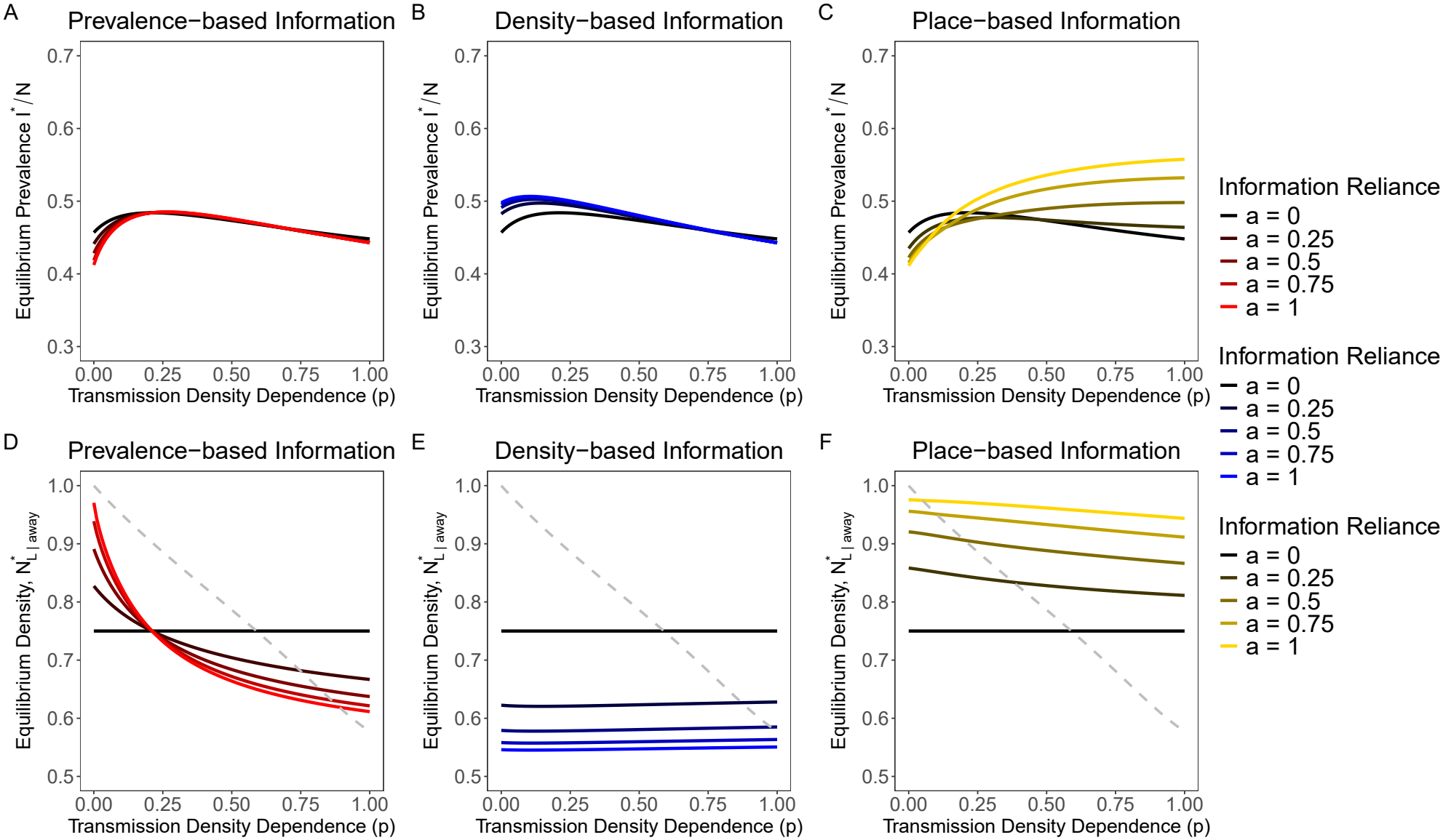
Host behavioral responses under slow movement. The effect of risk-averse host behavior on global equilibrium disease prevalence (top row) and equilibrium proportion of hosts in the low *β* patch (bottom row) in the slow movement case. Colors denote host reliance on information about local prevalence (A,D), local density (B,E), and local transmission coefficient (C,F). The gray dashed lines in the bottom row denote the “optimal” proportion of hosts in the low *β* patch that minimizes equilibrium global prevalence. Parameters: *n*_*trips*_ = 0.1, 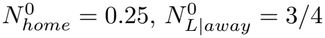, *ℛ*_0_ = 2, 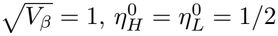, *c*_*R*_ = 10.

#### S2.1.2 Variable baseline spatial distribution, 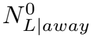

In figures S2 and S3, we show the equivalent of figure 2 along a gradient of initial host distributions ranging from 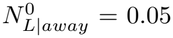 to 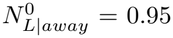. The goal of these figures is to demonstrate how the conceptual principles shown in Figure 3b play out in practice, as described in the main text.

**Figure S2:**
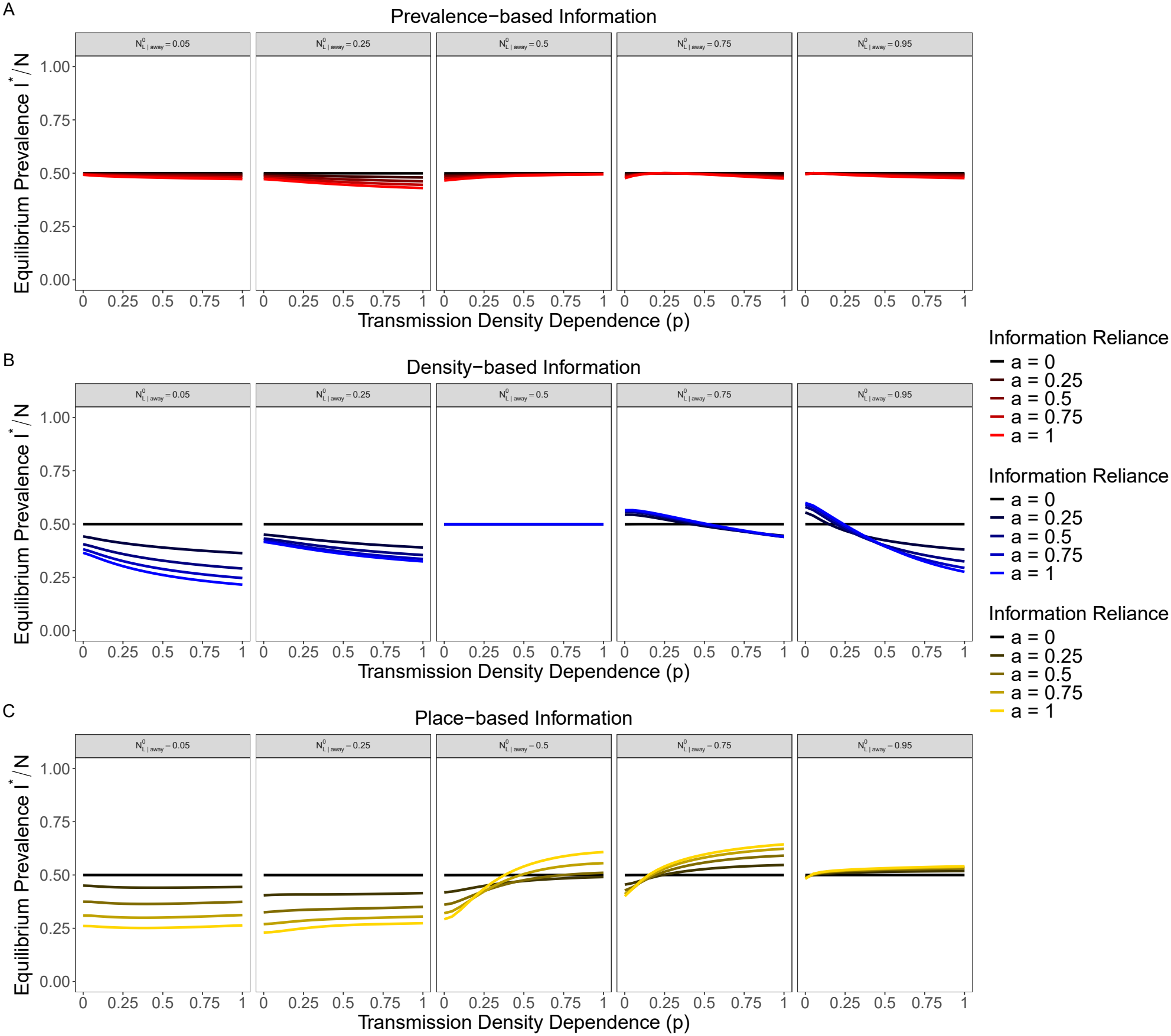
The effect of risk-averse host behavior for different baseline host distributions. Each panel shows global equilibrium disease prevalence as a function of the dependence (*p*) of transmission on host density. The baseline time spent in the low *β* location 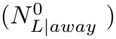 increases across panels from left to right. Colors denote host reliance on information about local prevalence (A), local density (B), and local transmission coefficient (C). The gray dashed lines in the bottom row denote the “optimal” proportion of hosts in the low *β* patch that minimizes equilibrium global prevalence. Note that detrimental behavior is conditional on *p*, 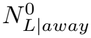, and the information type. Parameters: *n*_*trips*_ = 10, 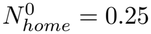, *ℛ*_0_ = 2, 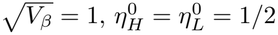, *c*_*R*_ = 10.

**Figure S3:**
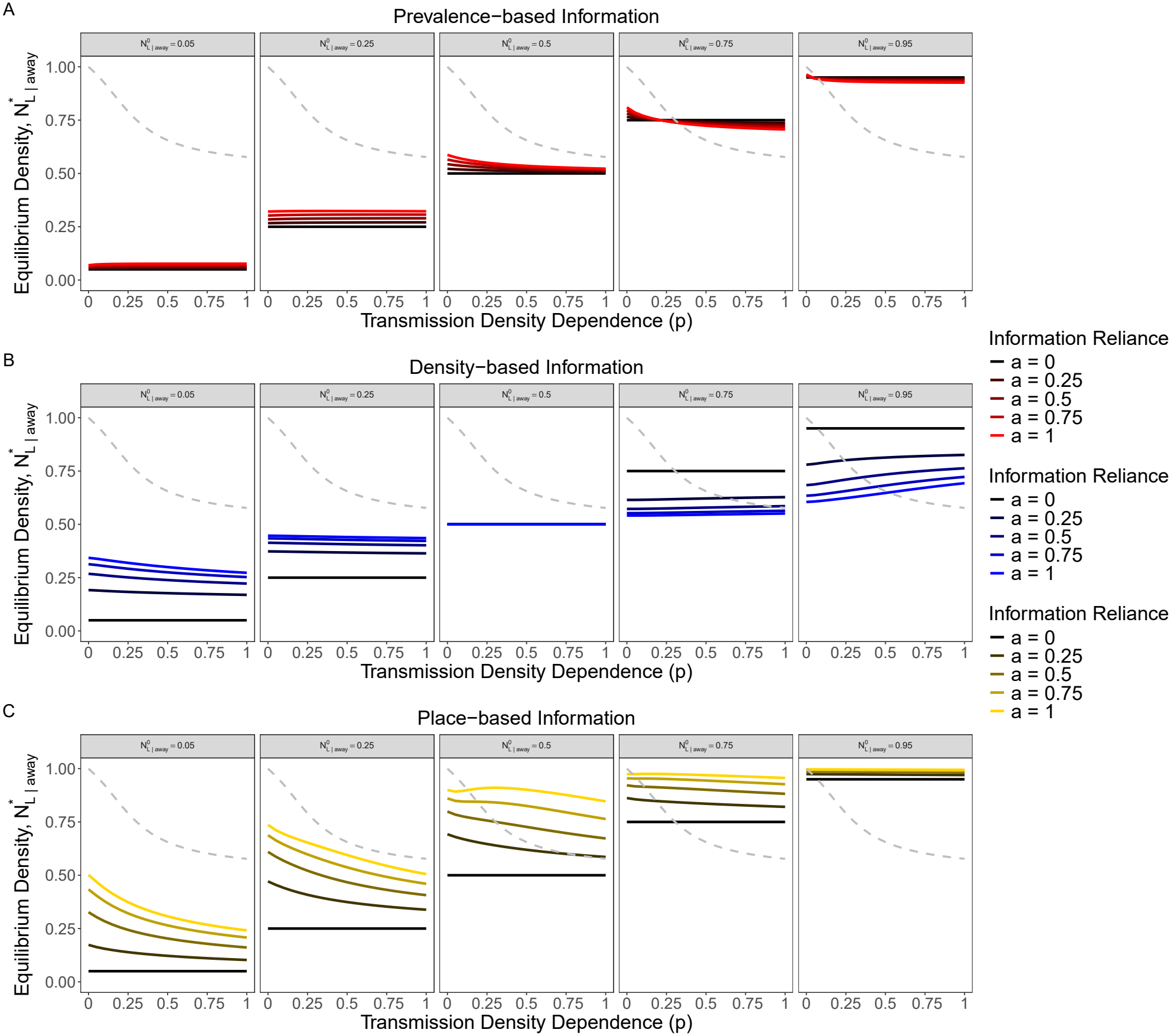
Shifts in distribution of individuals corresponding to the results in Figure S2. Each panel shows the equilibrium proportion of hosts in the low *β* patch as a function of the dependence (*p*) of transmission. The baseline time spent in the low *β* location 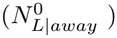 increases across panels from left to right. Colors denote host reliance on information about local prevalence (A), local density (B), and local transmission coefficient (C). Black lines show baseline behavior and gray dashed lines show the optimum. Parameters: *n*_*trips*_ = 10, 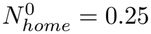, *ℛ*_0_ = 2, 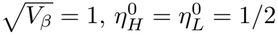, *c*_*R*_ = 10.

### S2.2 Interaction between information types

#### S2.2.1 Hosts at baseline spend the majority of their time in the high *β* **patch**, 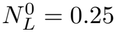

Figures S4, S5 and S6 are equivalents of figures 5, 6 and 7 except that hosts spend most of their time in the high risk patch in the absence of disease 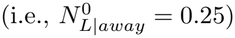. As with the previous section, the goal of these figures is to demonstrate how the conceptual principles shown in Figure 3b play out in the case where hosts use multiple types of information. As noted in the main text, behavioral responses were never detrimental over the parameters shown in Figures S4-S6 and tended to result in larger shifts in the spatial distribution of hosts.

**Figure S4:**
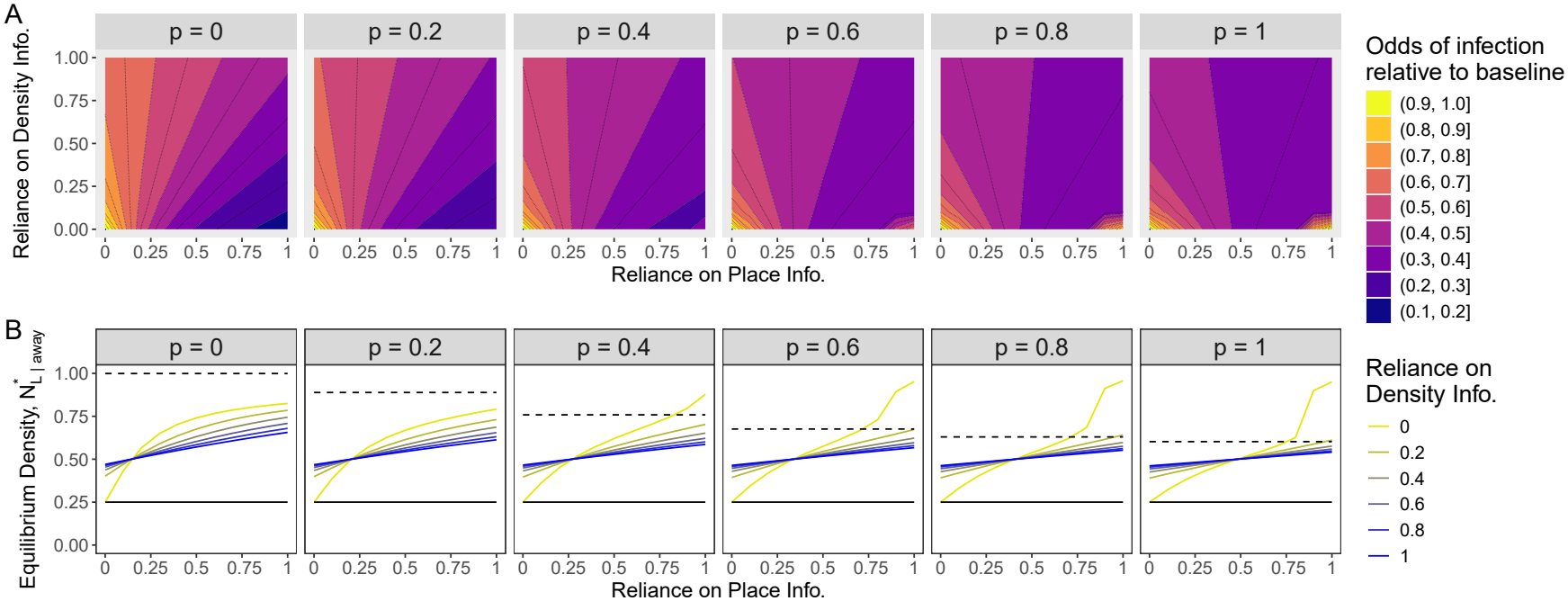
Behavioral effects and responses when hosts spend the majority of their time under baseline in the high *β* patch and use place and density information. A) Contour plots of the odds of a randomly chosen individual being infected relative given risk-averse behavior relative at equilibrium to the baseline case with no risk-averse behavior, given as a function of host reliance on place-based information (x-axis) and density-based information (y-axis). Lines represent the dividing lines and midpoints for each color bin. The thick black line separates beneficial behavioral responses (odds *<* 1) from detrimental behavioral responses (odds *>* 1). B) Equilibrium proportion of hosts in the low *β* patch as a function of reliance of place-based information (x-axis) and density-based information (colors). The black line gives the proportion in the absence of risk-averse behavior while the dashed line gives the distribution of hosts that minimizes global equilibrium prevalence. Lines in the panels of B correspond to horizontal slices in panels of A. Parameters: *n*_*trips*_ = 10, 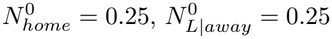, *ℛ*_0_ = 2, 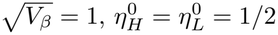, *c*_*R*_ = 20.

**Figure S5:**
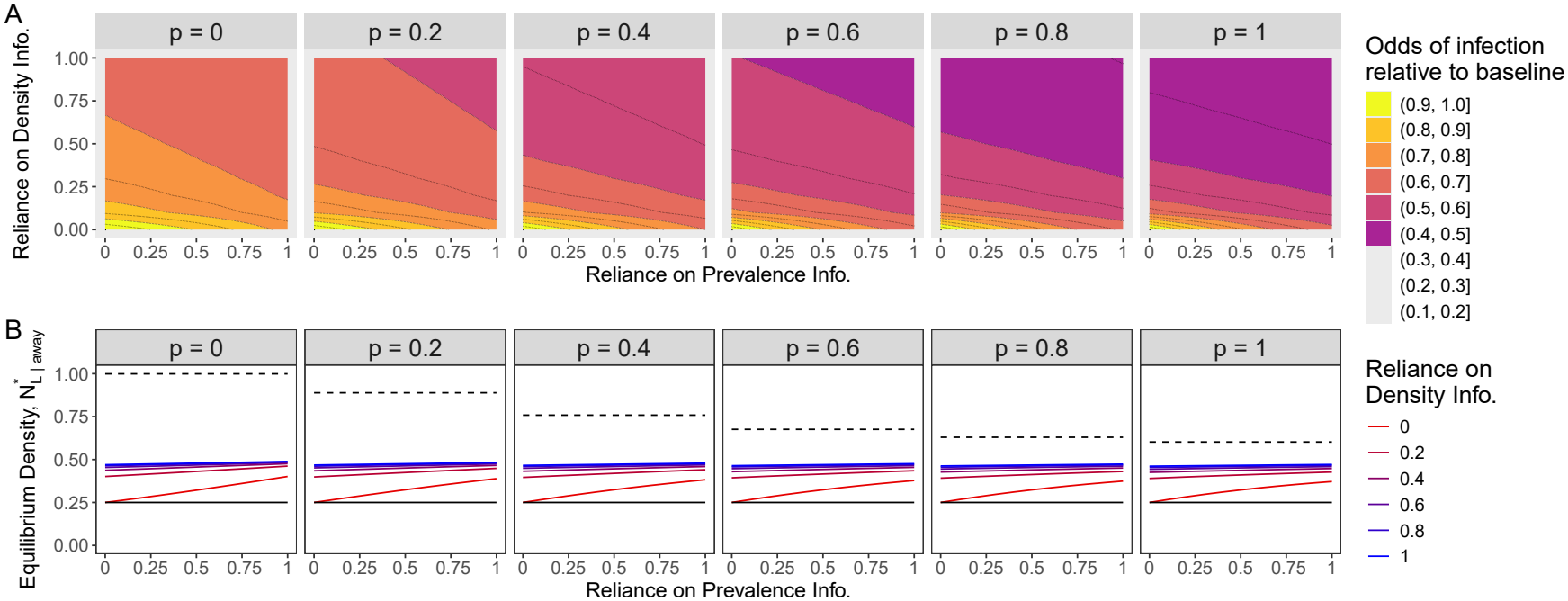
Behavioral effects and responses when hosts spend the majority of their time under baseline in the high *β* patch and use prevalence and density-based information. A) Contour plots of the odds of a randomly chosen individual being infected relative given risk-averse behavior relative at equilibrium to the baseline case with no risk-averse behavior, given as a function of host reliance on prevalence-based information (x-axis) and density-based information (y-axis). Lines represent the dividing lines and midpoints for each color bin. The thick black line separates beneficial behavioral responses (odds *<* 1) from detrimental behavioral responses (odds *>* 1). B) Equilibrium proportion of hosts in the low *β* patch as a function of reliance of prevalence-based information (x-axis) and density-based information (colors). The black line gives the proportion in the absence of risk-averse behavior while the dashed line gives the distribution of hosts that minimizes global equilibrium prevalence. Lines in the panels of B correspond to horizontal slices in panels of A. Unless otherwise noted, the parameters were *n*_*trips*_ = 10, 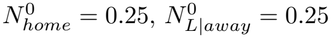, *ℛ*_0_ = 2, 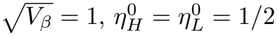, *c*_*R*_ = 20.

**Figure S6:**
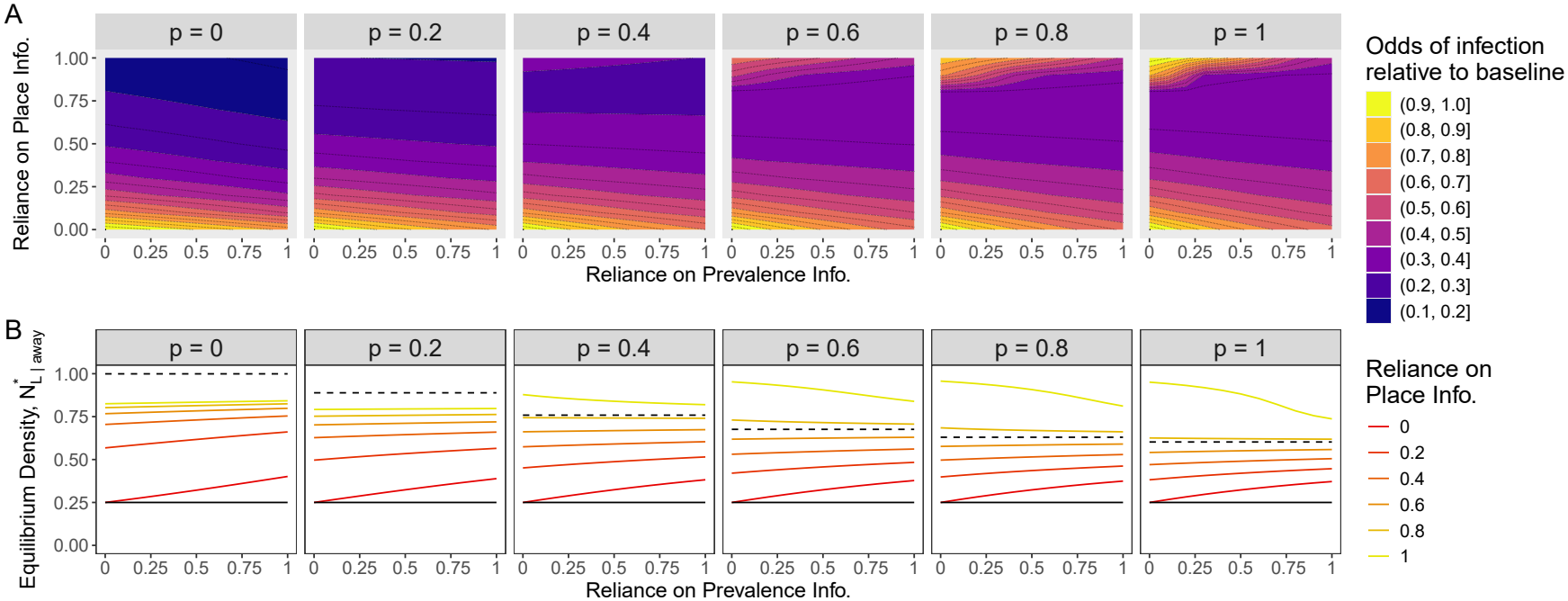
Behavioral effects and responses when hosts spend the majority of their time under baseline in the high *β* patch and use prevalence and place-based information. A) Contour plots of the odds of a randomly chosen individual being infected relative given risk-averse behavior relative at equilibrium to the baseline case with no risk-averse behavior, given as a function of host reliance on prevalence-based information (x-axis) and place-based information (y-axis). Lines represent the dividing lines and midpoints for each color bin. The thick black line separates beneficial behavioral responses (odds *<* 1) from detrimental behavioral responses (odds *>* 1). B) Equilibrium proportion of hosts in the low *β* patch as a function of reliance of prevalence-based information (x-axis) and place-based information (colors). The black line gives the proportion in the absence of risk-averse behavior while the dashed line gives the distribution of hosts that minimizes global equilibrium prevalence. Lines in the panels of B correspond to horizontal slices in panels of A. Unless otherwise noted, the parameters were *n*_*trips*_ = 10, 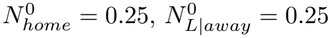, *ℛ*_0_ = 2, 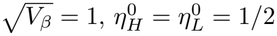, *c*_*R*_ = 20.

##### High spatial variation, *V*_*β*_ = 4

Figures S7, S8 and S9 are equivalents of figures 5, 6 and 7 except that the spatial variation in transmission coefficients *β* has been increased by a factor of four (i.e., *V*_*β*_ = 4). The most significant effect of increased spatial variation in transmission on the results is that the optimal distribution 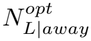 is less sensitive to the transmission density-dependence *p*, attaining only a value of 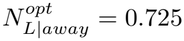 when *p* = 1 and *V*_*β*_ = 4 as compared to 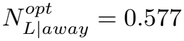 when *p* = 1 and *V*_*β*_ = 1. As a result, when transmission is purely density dependence, 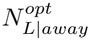 is very close to the baseline distribution 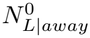. This causes behavior to become detrimental over a very wide range of information usage, as can be seen in the right-most panels of figure S7, S8 and S9

**Figure S7:**
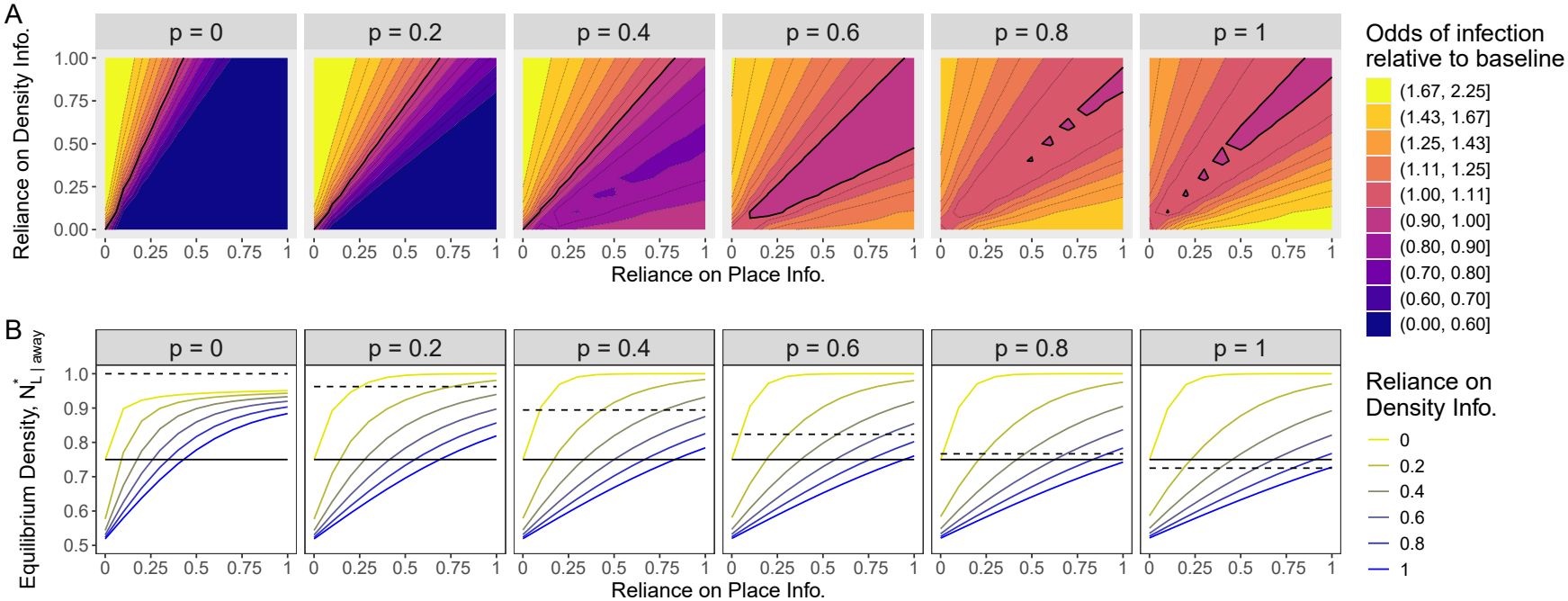
Behavioral effects and responses when there is high spatial variation in transmission and hosts use place and density-based information. A) Contour plots of the odds of a randomly chosen individual being infected relative given risk-averse behavior relative at equilibrium to the baseline case with no risk-averse behavior, given as a function of host reliance on place-based information (x-axis) and density-based information (y-axis). Lines represent the dividing lines and midpoints for each color bin. The thick black line separates beneficial behavioral responses (odds *<* 1) from detrimental behavioral responses (odds *>* 1). B) Equilibrium proportion of hosts in the low *β* patch as a function of reliance of place-based information (x-axis) and density-based information (colors). The black line gives the proportion in the absence of risk-averse behavior while the dashed line gives the distribution of hosts that minimizes global equilibrium prevalence. Lines in the panels of B correspond to horizontal slices in panels of A. Unless otherwise noted, the parameters were *n*_*trips*_ = 10, 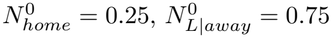, *ℛ*_0_ = 2, 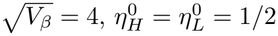, *c*_*R*_ = 20.

**Figure S8:**
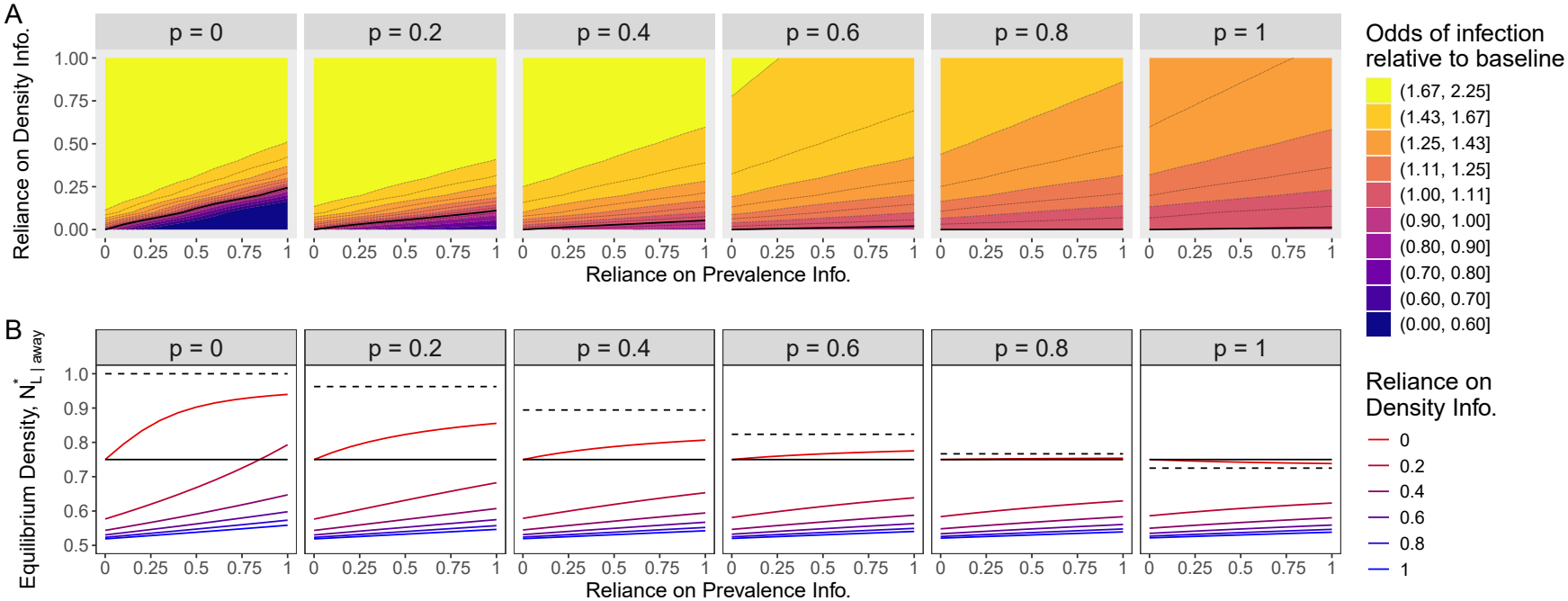
Behavioral effects and responses when there is high spatial variation in transmission and hosts use prevalence and density-based information. A) Contour plots of the odds of a randomly chosen individual being infected relative given risk-averse behavior relative at equilibrium to the baseline case with no risk-averse behavior, given as a function of host reliance on prevalence-based information (x-axis) and density-based information (y-axis). Lines represent the dividing lines and midpoints for each color bin. The thick black line separates beneficial behavioral responses (odds *<* 1) from detrimental behavioral responses (odds *>* 1). B) Equilibrium proportion of hosts in the low *β* patch as a function of reliance of prevalence-based information (x-axis) and density-based information (colors). The black line gives the proportion in the absence of risk-averse behavior while the dashed line gives the distribution of hosts that minimizes global equilibrium prevalence. Lines in the panels of B correspond to horizontal slices in panels of A. Unless otherwise noted, the parameters were *n*_*trips*_ = 10, 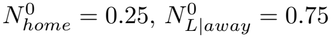, *ℛ*_0_ = 2, 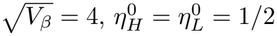, *c*_*R*_ = 20.

**Figure S9:**
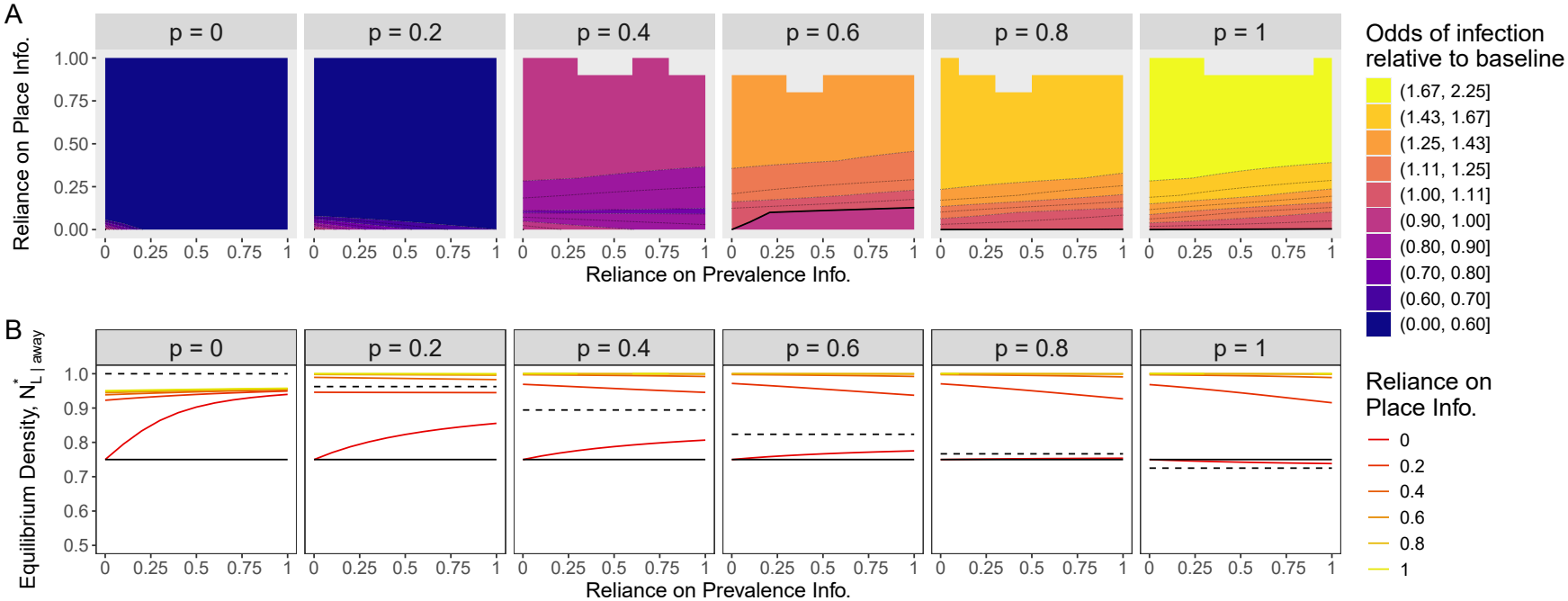
Behavioral effects and responses when there is high spatial variation in transmission and hosts use prevalence and place-based information. A) Contour plots of the odds of a randomly chosen individual being infected relative given risk-averse behavior relative at equilibrium to the baseline case with no risk-averse behavior, given as a function of host reliance on prevalence-based information (x-axis) and place-based information (y-axis). Lines represent the dividing lines and midpoints for each color bin. The thick black line separates beneficial behavioral responses (odds *<* 1) from detrimental behavioral responses (odds *>* 1). B) Equilibrium proportion of hosts in the low *β* patch as a function of reliance of prevalence-based information (x-axis) and place-based information (colors). The black line gives the proportion in the absence of risk-averse behavior while the dashed line gives the distribution of hosts that minimizes global equilibrium prevalence. Lines in the panels of B correspond to horizontal slices in panels of A. Grey regions represent parameter values where extremely low densities in the high *β* patch led local prevalence to be undefined, causing model non-convergence. Unless otherwise noted, the parameters were *n*_*trips*_ = 10, 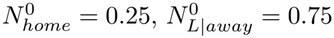, *ℛ*_0_ = 2, 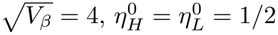, *c*_*R*_ = 20.

##### Slow Movement, *n*_*trips*_ = 0.1

Figures S10, S11 and S12 are equivalents of figures 5, 6 and 7 except that host movement is two orders of magnitude slower (*n*_*trips*_ = 0.1). As discussed in the section above describing slow movement in the case of single types of information, the slow movement represents an alternative movement scenario in which hosts go on longer, infrequent, long-distance trips rather than shorter, frequent, small-scale trips. Comparing S10 with 5 shows that our results qualitatively hold in this alternative, larger-scale movement regime (note the difference in color scale). The primary difference between the fast and slow-movement scenarios is that the effect of prevalence information on host movement is substantially greater when movement is slow (Figures S11b and S12b). Thus, when *p* = 0 and density information is detrimental, there is wider range of reliance on density information (i.e., *a*_*dens*_ values) that can be correct by adding prevalence information (compare the right most panels of figure S11 to the right most panels of figure 6. Similar, when *p* = 1 and place information is detrimental, there is a wider range of reliance on place information (i.e., *a*_*place*_ values) that can be corrected by adding prevalence information (compare the right most panels of figure S12 to the right most panels of figure 7. Note also that in the middle and right-hand panels of S11, there is variation in the odds of infection but this variation is so small that it is not differentiated by the color scale used in the figure.

**Figure S10:**
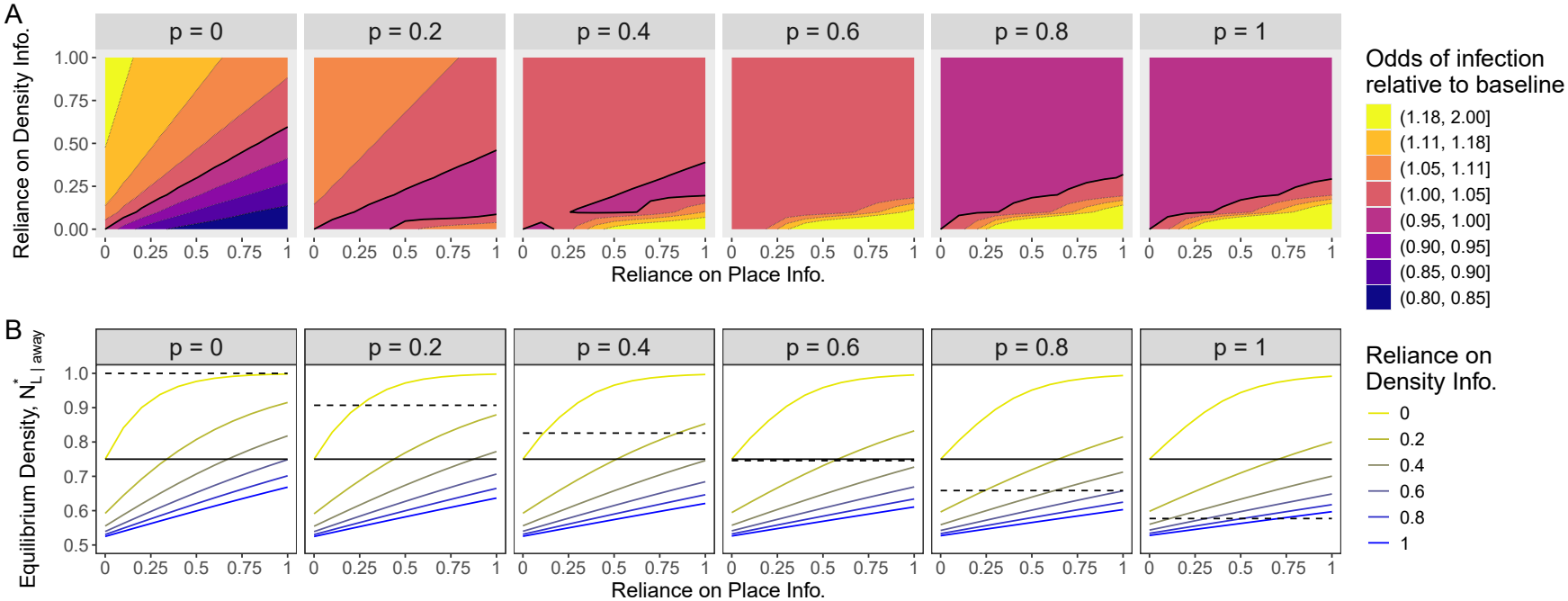
Behavioral effects and responses when there is slow host movement and hosts use place and density-based information. A) Contour plots of the odds of a randomly chosen individual being infected relative given risk-averse behavior relative at equilibrium to the baseline case with no risk-averse behavior, given as a function of host reliance on place-based information (x-axis) and density-based information (y-axis). Lines represent the dividing lines and midpoints for each color bin. The thick black line separates beneficial behavioral responses (odds *<* 1) from detrimental behavioral responses (odds *>* 1). B) Equilibrium proportion of hosts in the low *β* patch as a function of reliance of place-based information (x-axis) and density-based information (colors). The black line gives the proportion in the absence of risk-averse behavior while the dashed line gives the distribution of hosts that minimizes global equilibrium prevalence. Lines in the panels of B correspond to horizontal slices in panels of A. Unless otherwise noted, the parameters were *n*_*trips*_ = 0.1, 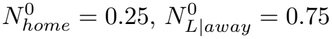, *ℛ*_0_ = 2, 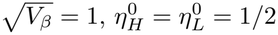, *c*_*R*_ = 20.

**Figure S11:**
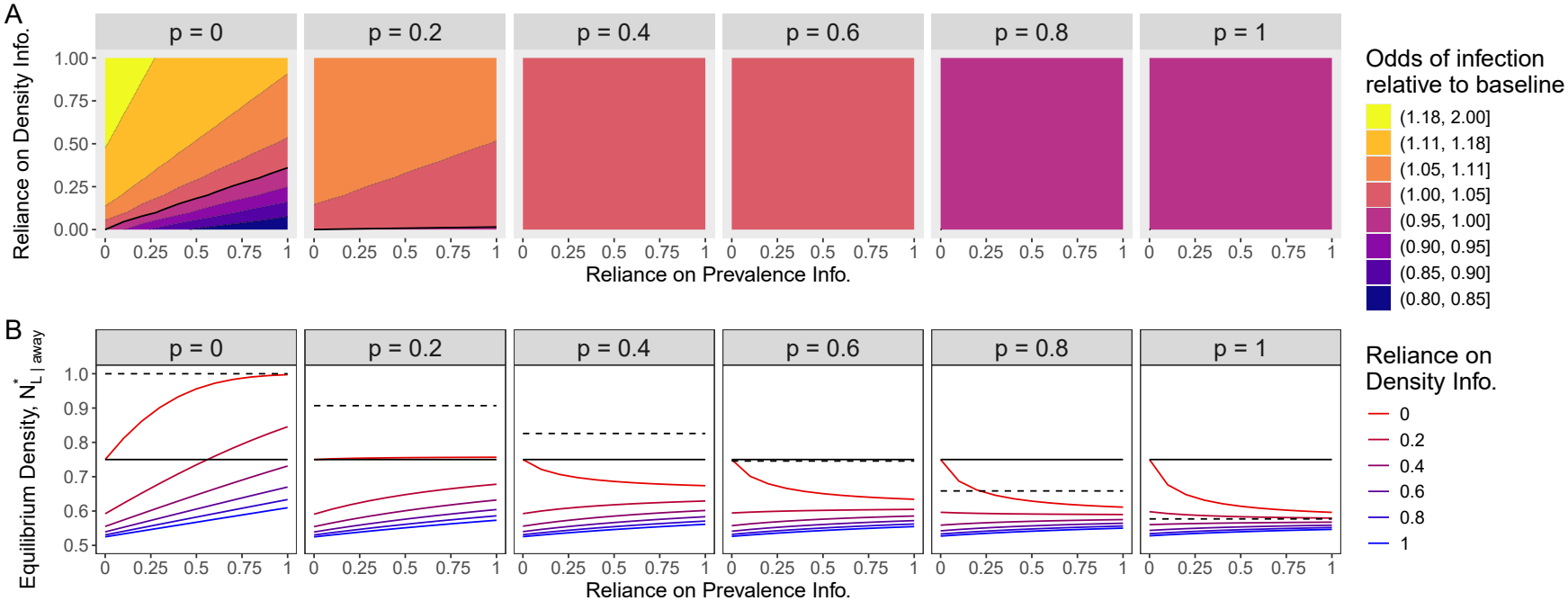
Behavioral effects and responses when there is slow host movement and hosts use prevalence and density-based information. A) Contour plots of the odds of a randomly chosen individual being infected relative given risk-averse behavior relative at equilibrium to the baseline case with no risk-averse behavior, given as a function of host reliance on prevalence-based information (x-axis) and density-based information (y-axis). Lines represent the dividing lines and midpoints for each color bin. The thick black line separates beneficial behavioral responses (odds *<* 1) from detrimental behavioral responses (odds *>* 1). B) Equilibrium proportion of hosts in the low *β* patch as a function of reliance of prevalence-based information (x-axis) and density-based information (colors). The black line gives the proportion in the absence of risk-averse behavior while the dashed line gives the distribution of hosts that minimizes global equilibrium prevalence. Lines in the panels of B correspond to horizontal slices in panels of A. Unless otherwise noted, the parameters were *n*_*trips*_ = 0.1, 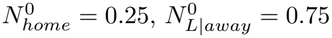, *ℛ*_0_ = 2, 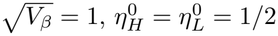, *c*_*R*_ = 20.

**Figure S12:**
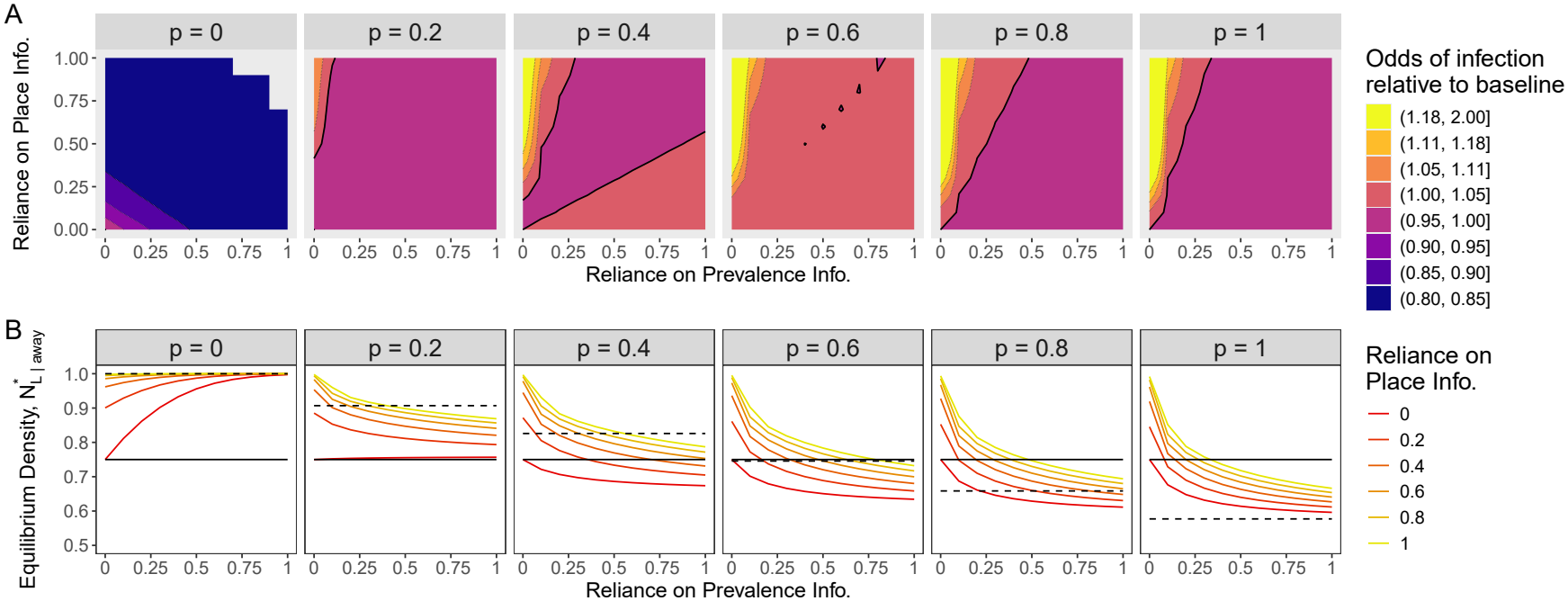
Behavioral effects and responses when there is slow host movement and hosts use prevalence and place-based information. A) Contour plots of the odds of a randomly chosen individual being infected relative given risk-averse behavior relative at equilibrium to the baseline case with no risk-averse behavior, given as a function of host reliance on prevalence-based information (x-axis) and place-based information (y-axis). Lines represent the dividing lines and midpoints for each color bin. The thick black line separates beneficial behavioral responses (odds *<* 1) from detrimental behavioral responses (odds *>* 1). B) Equilibrium proportion of hosts in the low *β* patch as a function of reliance of prevalence-based information (x-axis) and place-based information (colors). The black line gives the proportion in the absence of risk-averse behavior while the dashed line gives the distribution of hosts that minimizes global equilibrium prevalence. Lines in the panels of B correspond to horizontal slices in panels of A. Unless otherwise noted, the parameters were *n*_*trips*_ = 0.1, 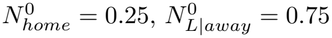, *ℛ*_0_ = 2, 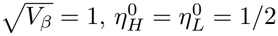, *c*_*R*_ = 20.

